# Metabolically regulated synaptic plasticity in all synapses produces stability and E/I balance, and forms memories in neural networks

**DOI:** 10.64898/2026.12.25.776747

**Authors:** Chaitanya Chintaluri, Tim P. Vogels

## Abstract

Synaptic plasticity rules are usually fitted to spiking data or to network-level objectives. Both approaches leave large, degenerate spaces of admissible rules which typically need additional homeostatic machinery for stability. Further, it’s unclear how synapses can sense the global objectives they are supposed to establish. Here we propose that plasticity serves an objective every neuron can sense locally: its own metabolic health. This matters, because mitochondria produce harmful reactive oxygen species both when ATP demand outstrips supply, and when ATP turnover is low, so neurons should hold their expenditure at an intermediate optimum. We introduce a metabolically regulated synaptic plasticity rule (MRSP) that pursues this optimum by down-regulating synapses when metabolic turn-over is high and up-regulating them when there is metabolic capacity, such that a spike-timing and rate-history dependent and metabolically-varying plasticity window emerges naturally. When applied to excitatory and inhibitory synapses alike, MRSP produces detailed excitatory–inhibitory balance with low, irregular firing without target rates, weight bounds or normalisation and that is indefinitely stable in recurrent networks. Receptive fields of single neurons mirror the structure of their inputs, but neuromodulatory action on metabolic variables, together with slowly decaying synaptic weight floors can reshape their composition of weights. In recurrent networks memory assemblies can be formed from external stimuli and recalled from partial cues. MRSP thus recasts Hebb’s “metabolic change” as a single, cell-autonomous principle for stability and learning, and predicts that manipulating mitochondrial state should shift experimentally observed spike- and rate-dependent plasticity.

## Introduction

Neural network connectivity is established during development and altered by activity throughout an animal’s life. The plasticity rules that govern these alterations are thought to detect causal relations between neurons, popularised by Hebb’s postulate that a synapse is strengthened when the presynaptic cell repeatedly takes part in firing the postsynaptic one^1^. Since then, a number of rules have been characterised experimentally and in modelling studies as depending on millisecond timing differences of pre- and postsynaptic spikes^2–4^, as well as, among other factors, the rate history^5^, postsynaptic voltage, dendritic location^6–8^, and the neuromodulatory state of their host neurons^9,10^. These rules are often assumed to be neuron- and synapse-type-specific. When implemented in recurrent networks, they typically require additional machinery to remain stable: unconstrained plasticity often produces positive feedback and runaway excitation. In biological brains, such instabilities are thought to be countered by homeostatic synaptic scaling^11,12^. In models, this can be implemented by heterosynaptic and consolidation terms^13,14^, by homeostatic control fast enough to track the instability^15–17^, or by inhibitory rules that hold the postsynaptic neuron at a prescribed target rate^18,19^. With such constraints, and when carefully tuned, these models reproduce stable, cortex-like activity, receptive field formation and perform memory storage^13,20,21^.

In past work, the parameters of any given rule are fit either to plasticity measurements^22,23^ or to a computational objective, such as a network-wide firing rate set-point or excitatory/inhibitory (E/I) balance. Both approaches leave the space of possible rules very large. Indeed, recent work shows that the solution space for a fully plastic recurrent network model is large and degenerate^24,25^. Possibly as a consequence, the overall design principles of both the plasticity rules and the network structures that they shape have remained opaque: rules can be constructed that learn, and remain stable, but what constrains their construction is not understood. This may be because these rules are ultimately designed to respond to neural activity and to serve global objective functions, such as stability, computation, or coding efficiency, which a local participant in the network cannot sense. How synapses might evaluate such an objective from locally available signals has not been specified, and why a synapse or a neuron should aim for global objectives beyond its immediate realm is unclear.

One quantity that *is* locally available and affects the neuron’s most fundamental functions is its metabolic state. The cost of a synapse to its host cell is measured in the consumption of its biological energy supply, i.e., ATP, necessary for its construction, maintenance, and activation^26,27^. The production and provision of ATP in neurons are the consequence of a metabolic conversion from glucose and other high-energy compounds by way of the mitochondria, and its shipment to the appropriate places; supply is spatially restricted and locally variable, so that synaptic terminals must often rely on local synthesis during activity^28^. The metabolic state of the neuron, and its subdomains, is therefore defined at or near the site of synaptic change by ATP delivery and use, and as such can be sensed at the synapse (Fig. 1A).

**Fig. 1.**
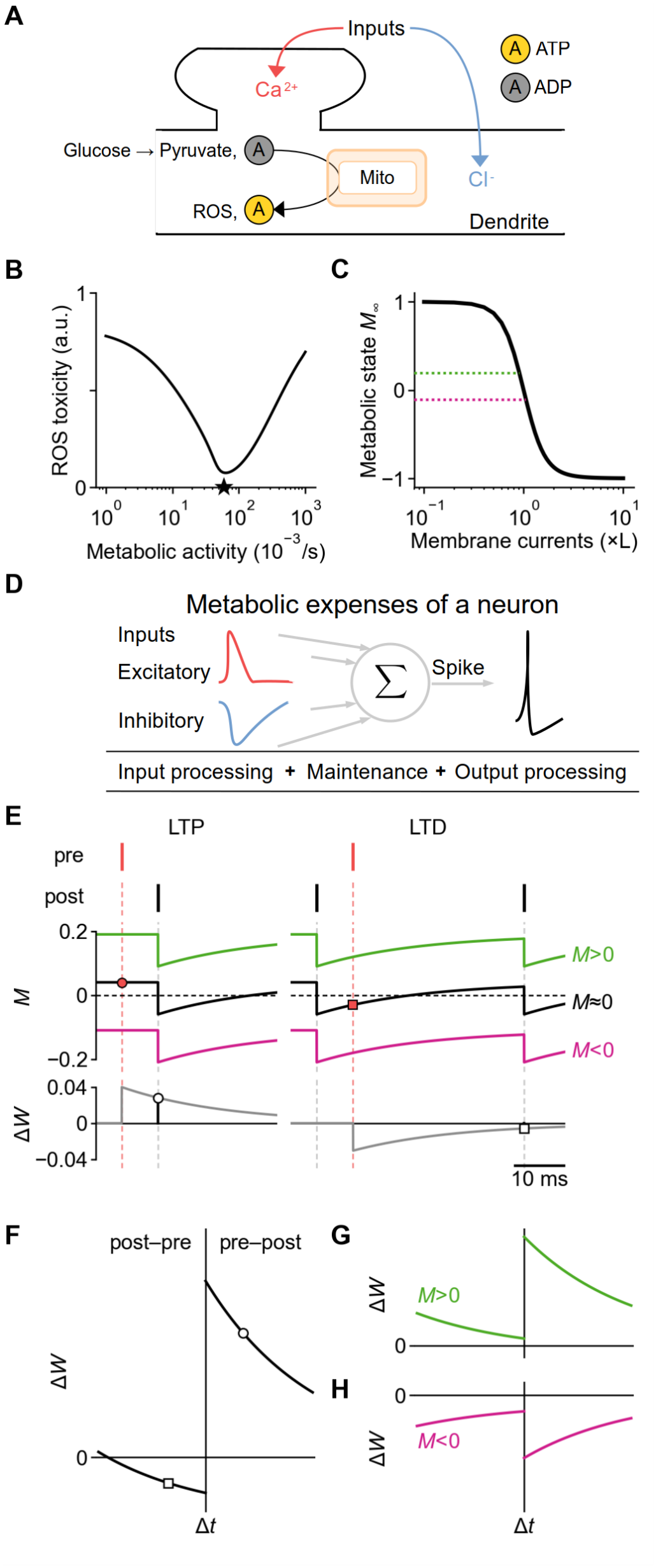
Synaptic plasticity as a means to achieve metabolic homeostasis. **A)** Synaptic inputs involve Ca^2+^ or Na^+^ influx (red) for excitation and Cl^*−*^ influx (blue) for inhibition. These ionic imbalances, alongside post-spike Na^+^-K^+^ shifts, are restored via ion pumps requiring ATP (golden A), which is replenished by mitochondria in exchange for ADP (grey A). **B)** Mitochondria produce reactive oxygen species (ROS) non-monotonically, peaking under conditions of severe ATP demand (low ATP) and low ATP production (scarce ADP). To minimise ROS exposure, the system targets the metabolic optimum (black star) by balancing ATP expenditure between these two metabolic extremes. **C)** To incorporate this into our leaky integrate-and-fire model, we introduce a variable *M*_*∞*_ that equals zero at the metabolic optimum (*L*), shifts to a depolarising current when non-spiking expenses are below optimum, and shifts to a hyperpolarising current when expenses exceed optimum. **D)** Neuronal metabolic expenses are divided into non-spiking costs, which comprise input-processing/ionic-restoring costs and cellular maintenance, and transient output-processing costs quantified as per-spike costs (*q*). While our previous work focused on modulating cellular excitability to metabolically regulate spiking (right), this work extends the framework by manipulating input weights to regulate expense allocation toward synaptic currents (left). **E)** Metabolically regulated plasticity naturally drives LTP-like (left) and LTD-like (right) states. In a metabolically sensitive LIF neuron, membrane potential (*V*_*m*_) and the ongoing metabolic state variable (*M* ) are reset following a spike by subtracting the per-spike cost (Q) from *M*, causing *M* to transiently drop before chasing *M*_*∞*_. Presynaptic spikes (red) are tagged with the current metabolic state (*M*_*post*_), which decays until the next postsynaptic spike (black) triggers a weight update (Δ*W* ). If a presynaptic spike arrives just before a postsynaptic spike (assuming *M*_*∞*_ *≈* 0+), the trace is positive, yielding LTP (left); if it arrives in the spike-shadow after the postsynaptic spike (when *M*_*post*_ is negative), the trace is negative, yielding LTD (right). **F)** Varying the pre- and postsynaptic spike timing naturally yields an STDP-like learning curve. **G)** This curve dynamically shifts based on the set-point *M*_*∞*_: ATP production stalls (scarce ADP) promotes LTP (green) irrespective of spike timing, whereas **H)** high ATP production promotes LTD (magenta) regardless of spike timing

The rate and local targets of ATP production have long been thought to be controlled by neural activity, i.e., dictated by the requirement for function. More recently, it has become apparent that the causal effect can go the other way, too: the metabolic state can affect neural computation, such as when ATP consumption outstrips supply. For example, cytosolic ATP gates potassium conductances through *K*_*ATP*_ channels, so a neuron’s excitability follows its ATP/ADP ratio through several independent mechanisms^29–34^.

The above mechanisms respond to metabolic shortage. The converse case, when ATP is consumed more slowly than it is produced, is less easily observable but not less consequential. Mitochondria generate reactive oxygen species (ROS) when ATP demand is very large, i.e., during high forward electron transport (FETROS, Fig. 1B, right-side of the trough), and also when ATP synthesis is limited by the availability of ADP (during reverse electron transport, RETROS, Fig. 1B, left-side of the trough)^35–40^. ROS challenges cellular health and is thus avoided best at intermediate expenditure rates; both over-production and under-utilization of ATP are detrimental to cellular health. A neuron’s acute bio-energetic challenge is thus a reliable metabolic turn-over at that intermediate state, not necessarily the minimisation of metabolic cost.

In previous work we have shown that neurons can maintain this intermediate state by regulating their own excitability and increasing ATP consumption, e.g., through spiking, and the consequent costs to rebalance Na-K ions, and vesicle loading^41^. Such *metabolic spikes* regulate the cell’s metabolism via its “output”. However, input processing also accounts for a share of a neuron’s energy expenditure through the restoration of the membrane potential after ionic flux (Fig. 1D)^26^. The energetic cost of synaptic plasticity and maintanance^42–47^ makes it conceivable that synaptic changes, which increase or decrease the metabolic load of a neuron^27^ can also serve a similar metabolic homeostatic function, but whether metabolic state can indeed control synaptic change has not been tested.

Here we show in a model that, yes, metabolic state can control plasticity in a meaningful way. A small modification to an entirely conventional plasticity rule^2,48,49^ suffices to produce stability and learning. In the conventional rule, a presynaptic spike leaves an arbitrary trace at the synapse that decays back to zero while it waits to be read out by the next postsynaptic spike. Here, we record the neuron’s momentary metabolic state *M* in the synaptic trace: a measure of how far the postsynaptic cell is from its energetic optimum, and in which direction.

We find that our rule applies to excitatory and inhibitory synapses and drives a single neuron to a detailed excitatory–inhibitory balance without a prescribed target rate, and stabilises recurrent networks indefinitely, though no change in stimuli could be learned. When we apply transient (neuro) modulation to our model neurons, our model supports the formation and retention of input-selective receptive fields and memory engrams in recurrent networks. We finish our study by mapping the model variables onto CaMKII signalling and postsynaptic scaffold complexes, and posit four predictions of our model of metabolically regulated synaptic plasticity (MRSP).

## Results

We began our investigation with the assumption that neurons obey a natural set-point of ATP consumption, due to a non-monotonic relationship between mitochondrial production of toxic reactive oxygen species (ROS) and its metabolic load (Fig. 1B). ROS concentrations rise both when ATP demand outstrips supply (FETROS) and when ADP becomes scarce (RETROS,^35–38^). The homeostatic response of neurons can be modelled as a depolarising or hyperpolarising current *I*_*M*_ proportional to the neuron’s metabolic state *M* (Methods). *M* is bounded, *M ∈* [*−*1, 1], and its steady state *M*_*∞*_ is a saturating function of the total input current *I*_sum_ = *I*_ex_ +|*I*_in_| that vanishes when the neuron sits at its metabolic optimum *L*. It is positive when the neuron is under-utilising ATP and negative when it is utilising more ATP than it can provide (Fig. 1C). In other words, *M* is the neuron’s signed distance from its optimum, available to the neuron without external reference. Our earlier work showed that it is possible to stabilise *M* at zero by controlling neural excitability, using per-spike expenses to consume surplus ATP^41^. We argued here that on longer time scales, other mechanisms of energy homeostasis than autonomous spiking may play a role. Towards this end, we separated a neuron’s energy budget by classes of expense (Fig. 1D). Beyond output-processing costs incurred per spike (*q*), a neuron also incurs non-spiking costs, including the cost of processing synaptic input and housekeeping costs. We focus on input costs, which are primarily accrued by ion pumps that draw ATP to restore the ionic loads of synaptic transmission (Fig. 1D). We posit that metabolically controlled synaptic plasticity allows a neuron to adjust its ATP expenditure by adjusting synaptic weights to find the most reliable combination of inputs and keep ROS levels at a minimum. The direction of that adjustment carries a direct, causal energetic meaning: strengthening a connection commits the cell to increased ATP expenditure, whereas weakening one decreases it (Discussion).

### Metabolically Regulated Synaptic Plasticity (MRSP)

We first illustrate the effect of MRSP in a single synapse. Unlike most conventional plasticity rules^2,48^ MRSP updates synaptic weights only when postsynaptic spikes occur, and a single synapse-specific trace *T* follows the metabolic state *M*_post_ of the postsynaptic neuron (Fig. 1E). More concretely, a presynaptic spike changes the memory trace *T ← T* + *M*_post_(*t*_pre_), where *M*_post_(*t*_pre_) is the metabolic state of the postsynaptic neuron at the time of a presynaptic spike; *T* decays exponentially towards zero otherwise with *τ*_*T*_ . When a postsynaptic spike occurs at time *t*_post_, the synaptic weight *W* is updated such that *W ← W* + *η T* (*t*_post_), where *η* is the learning rate of the synapse (Methods).

The effect of MRSP is best understood in a relatively quiescent neuron, when any postsynaptic spike depletes *M* by amount *q*, and casts a brief metabolic *shadow*, in which *M*_post_ *<* 0, before it recovers towards its set-point *M*_*∞*_ with time constant *τ*_*M*_ . In continued quiescence, with little synaptic input to turn over ATP, the set-point itself is positive (Fig. 1E, black trace). *M* follows *M*_*∞*_, and rises through zero, depolarises the neuron to threshold, spikes, and the cycle begins anew. According to our MRSP rule, a presynaptic spike arriving shortly before a postsynaptic spike is thus flagged with a value of *M*_post_, such that *T ← T* + *M*_post_(*t*_pre_) is positive at the subsequent postsynaptic spike, and *W* is potentiated (Fig. 1E, left, red dot). A presynaptic spike arriving shortly after a postsynaptic spike, on the other hand, falls into the metabolic shadow; *T* becomes negative and thus flags *W* for subsequent depression (Fig. 1E, right, red square). Intriguingly, the combination of a range of possible pre–post intervals in this setting reproduces the shape of a canonical STDP-like curve (Fig. 1F).

Note that the asymmetry of the learning windows is inherited from spike-triggered metabolic depletion, rather than from an imposed timing kernel. The width of the window is set by *τ*_*T*_ and *τ*_*M*_ . This means that the shape of the learning window is not a fixed property of the synapse but a consequence of the metabolic set-point *M*_*∞*_: In a scenario in which ATP production stalls because of the lack of ADP (RET-ROS, *M >* 0), the rule potentiates *W* at any pre-post interval (Fig.1E,G green line). On the other hand, when ATP production runs high (FET-ROS, *M <* 0), the rule depresses *W*, no matter what the temporal proximity of pre- and postsynaptic spike may be (Fig. 1E,H magenta line). In other words, the shape of the rule may *look* different, depending on the temporal proximity of pre- and postsynaptic spikes, as well as the rate history, the cost of a spike, and more broadly the metabolic state of the recorded neuron (supplementary materials). Timing dependence, rate dependence and a sliding plasticity threshold thus follow from one expression rather than from separate terms^50^.

### MRSP creates detailed EI-balanced receptive fields

We wondered what effect MRSP may have on the input/output function and receptive field of a neuron. We constructed one metabolically sensitive integrate-and-fire neuron with 400 excitatory and 100 inhibitory afferents that were divided into five input channels and driven by independent Ornstein-Uhlenbeck processes with a baseline rate of 4 Hz (Fig. 2A,B). Each channel preserved the same 4:1 excitatory-to-inhibitory ratio and allocated synapses homogeneously between input channels, such that each channel received 100 synapses in total (80E, 20I; Methods). All feedforward weights were plastic and initialised at zero. Learning rates of excitatory and inhibitory synapses were set at *η*_*ex*_ = 0.01 and *η*_*in*_ = 0.1, respectively (Fig. 2A, Methods). Upon commencement of the simulation, weights grew (Fig. 2E) and, after approx. 10^3^s, settled into a stable set of weights (Fig. 2C) whose currents approximately cancelled each other *channel-wise* (Fig. 2D,K,L), the signature of detailed E/I balance^51–54^, with residual and metabolic currents close to zero (Fig. 2I,J, Supplementary Materials).

**Fig. 2.**
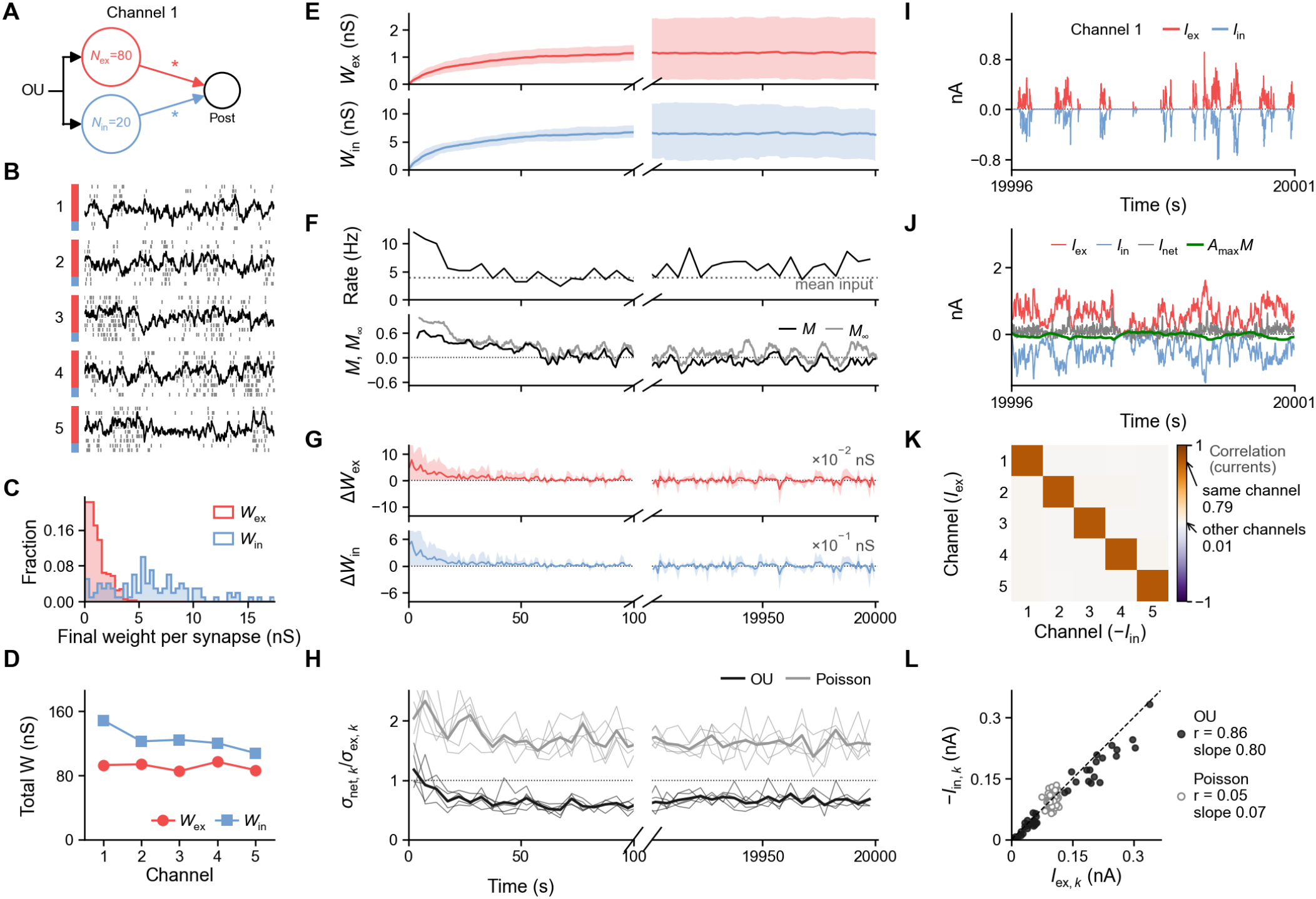
Metabolically regulated plasticity balances excitation and inhibition pathway by pathway when inputs are correlated. Five equal input channels (80 excitatory, red; 20 inhibitory, blue; zero initial weights; mean rate 4 Hz) project to one postsynaptic neuron. Inputs fire as Poisson processes whose rate is set by one Ornstein-Uhlenbeck (OU) process per channel, shared by the channel’s excitatory and inhibitory inputs. **E–H**: first and last 100 s of 20,000 s. **A)** One channel; *: plastic synapses. **B)** Spikes of 8 excitatory and 2 inhibitory inputs per channel and the OU drive (black), last 5 s. **C)** Final weights per synapse. **D)** Total excitatory (circles) and inhibitory (squares) weight per channel. **E)** Mean weight per synapse (shaded: 10th–90th percentiles). **F)** Postsynaptic rate (dotted: mean input rate); metabolic state *M* (black) converges to its set-point, below *M*_*∞*_ (gray). **G)** Weight changes per second shrink but persist. **H)** Within-channel cancellation *σ*(*I*_ex,*k*_ + *I*_in,*k*_)*/σ*(*I*_ex,*k*_) per channel (thin) and mean (thick): below 1 within *∼*20 s for OU (black), above 1 for independent Poisson inputs (grey; Supp. Fig. 1). **I)** Channel-1 excitatory and inhibitory currents rise and fall together, last 5 s. **J)** Excitatory (red), inhibitory (blue), net (grey) and metabolic (green) currents, last 5 s. **K)** Correlation of excitatory and inhibitory currents across input channels: high within, absent between input channels. **L)** Inhibitory against excitatory current per channel; each dot is a 0.5 s mean over the last 5 s (5 input channels *×* 10 bins); dashed: identity. *r* and slope: 0.5 s bins over 300–20,000 s, per channel, averaged over input channels. OU (black), Poisson (gray) (Supp. Fig 1).

When the metabolic optimum was reached, traces became very small (*T*_*i*_ *≈* 0), and plasticity slowed down dramatically (Fig. 2 F,G). In other words, the cell no longer allocated energy towards plasticity. The resulting receptive field appeared flat. Net inhibitory weight across all channels was slightly stronger than net excitatory weight (Fig. 2D; Discussion). No weight normalisation, upper bound or decay terms were required to stabilise synaptic growth. Reaching the balanced regime, with small residual membrane currents, also stabilised spiking at low firing rates (approx. 4 Hz) with irregular spike patterns (Fig. 2 D,J).

The reason for both the EI balance and low firing rate effects of the rule is that MRSP tracks a set-point at which M converged to zero, so it tracks the ROS minimum (Figs.1B, 2F). Detailed balance is not an explicit objective but is nevertheless established, because it is a stable configuration that holds the neuron at the metabolic optimum (Discussion). Because MRSP can be interpreted as a competition to use up available resources, we wondered how the learning rate affected both firing rate and successful EI balance. A search over different learning rates *η* showed that all but the most pathological ratios of E and I learning rates led to stable synapse configurations (Supplementary).

### MRSP stabilises networks indefinitely

Next, we implemented MRSP in every synapse of a sparsely connected recurrent network of 800 excitatory and 200 inhibitory LIF neurons with metabolic homeostasis (Methods,^41^, Fig. 3A). We initialised the network with zero-strength weights for every synapse and began the simulation without any additional external input currents. Activity developed from silence into a stable, sustained, asynchronous and irregular regime^55–57^ for the full 10^5^s duration of our simulation (Fig. 3 B). Initially, activity spawned not from synaptic transmission, but from metabolically induced depolarisation and threshold crossings, as expected from homeostatic regulation of excitability^41^. Subsequently, synapses that experienced coincidental pre– and postsynaptic activity strengthened their weights according to MRSP, such that excitatory and inhibitory currents remained balanced, as observed in the single-neuron model (Fig.2). The metabolic currents gradually shrank toward zero as synaptic input and output spikes expended the neuron’s metabolic capacity (Fig. 3 B,G). After 3000s, excitatory and inhibitory weight distributions were long-tailed (Fig. 3 C,D) and membrane currents were balanced (Fig. 3B, top panels). The network converged to low, stable, asynchronous and irregular baseline activity with slowly drifting weights (Fig. 3 C-F, Supp. Fig. 5). Despite the fact that each neuron only adjusted its weights locally, according to its own energy budget, the network stabilised as a whole, without a shared error signal, global weight normalisation, or local homeostatic rate targets.

**Fig. 3.**
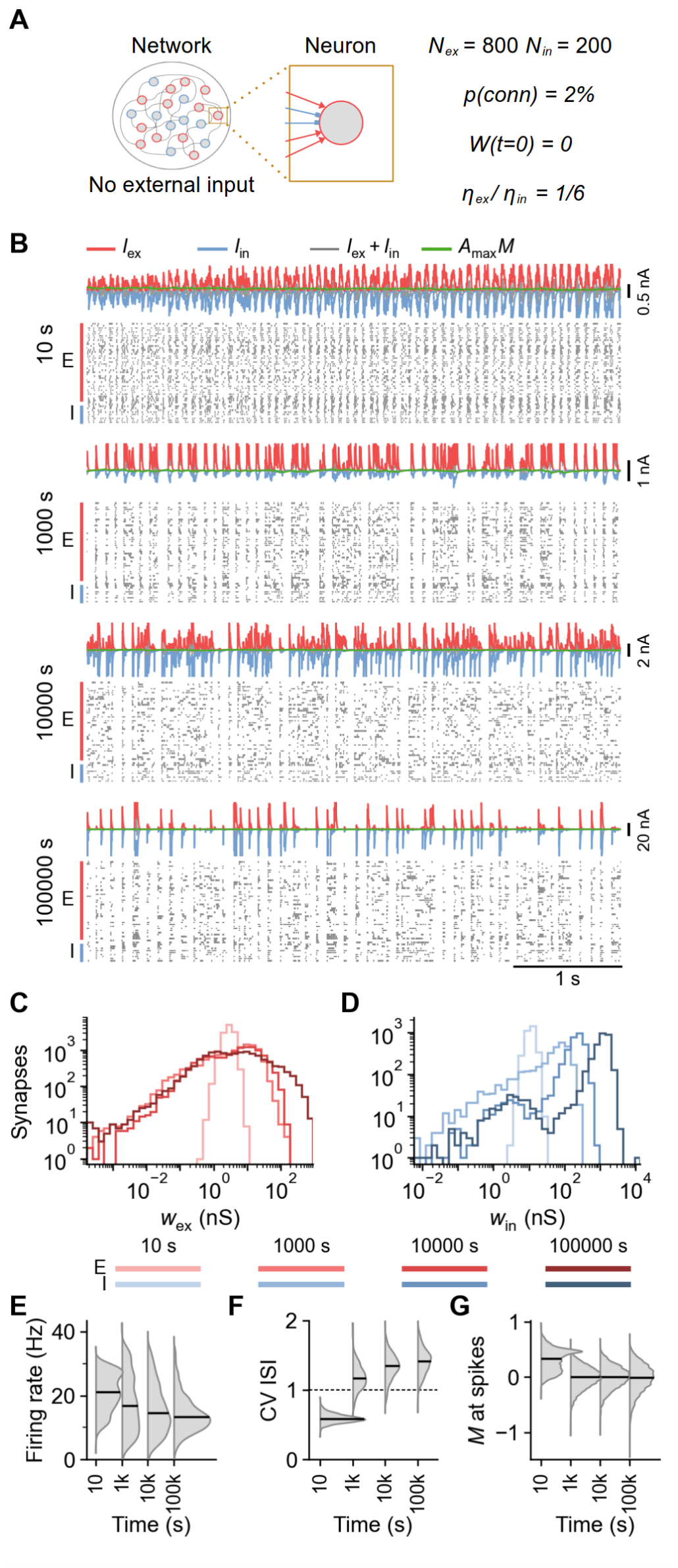
Metabolically regulated plasticity shapes the activity of a recurrent network. **A)** A recurrent network of 1,000 metabolically sensitive neurons (800 E, 200 I), connected with 2% probability and initialized with zero weights at *t* = 0; *η*_in_*/η*_ex_ = 6. **B)** Network activity at four time points (10, 1,000, 10,000 and 100,000 s). Top of each row: excitatory (red), inhibitory (blue), net synaptic (grey) and metabolic (*A*_max_*M*, green) currents of one E neuron over the last 5 s before each time point, sampled every 1 ms; each row has its own current scale (bar, nA). Bottom: raster of every 20th neuron (40 E above 10 I) over the same 5 s. **C, D)** Excitatory (C) and inhibitory (D) weights onto E neurons at the four time points (light to dark), on log–log axes with logarithmic bins; zero weights are not shown. **E–G)** Firing rate (E) and CV of the inter-spike intervals (F; neurons with at least three spikes; dashed line, CV = 1) of E neurons, and metabolic state *M* at all E spikes, just before each spike (G), over the 10 s before each time point. Half violins, kernel density estimates; black lines, medians.

Until now, we tested the proposed MRSP rule with regard to its homeostatic function, showing that it creates balanced, flat receptive fields and stable activity according to the network’s structural configuration. In that sense, it did not produce a substrate for computation. All synapses were equal, and no synapse carried additional, learned information that could represent sensory experience.

### Modulated MRSP can create tuned receptive fields

Next, we asked whether MRSP can reshape a receptive field to reflect experience. We started from the balanced steady state of the single-neuron model (*t*_0_; Methods) and stimulated each of the five input channels in turn, raising its rate from 4 to 10 Hz for 5 s (10 rounds; Fig. 4A,B). We read out the receptive field from the total weights at the end of training (*t*_1_), 1,000 s (*t*_2_), and 3,000 s (*t*_3_) later, and from the output rate evoked by brief pulses to each channel (with frozen weights during probe stimuli, Methods). Stimulation alone left both weights and evoked responses unchanged (Fig. 4D): MRSP returns any transient increase in input to the metabolic optimum (Supp. Fig. 8).

**Fig. 4.**
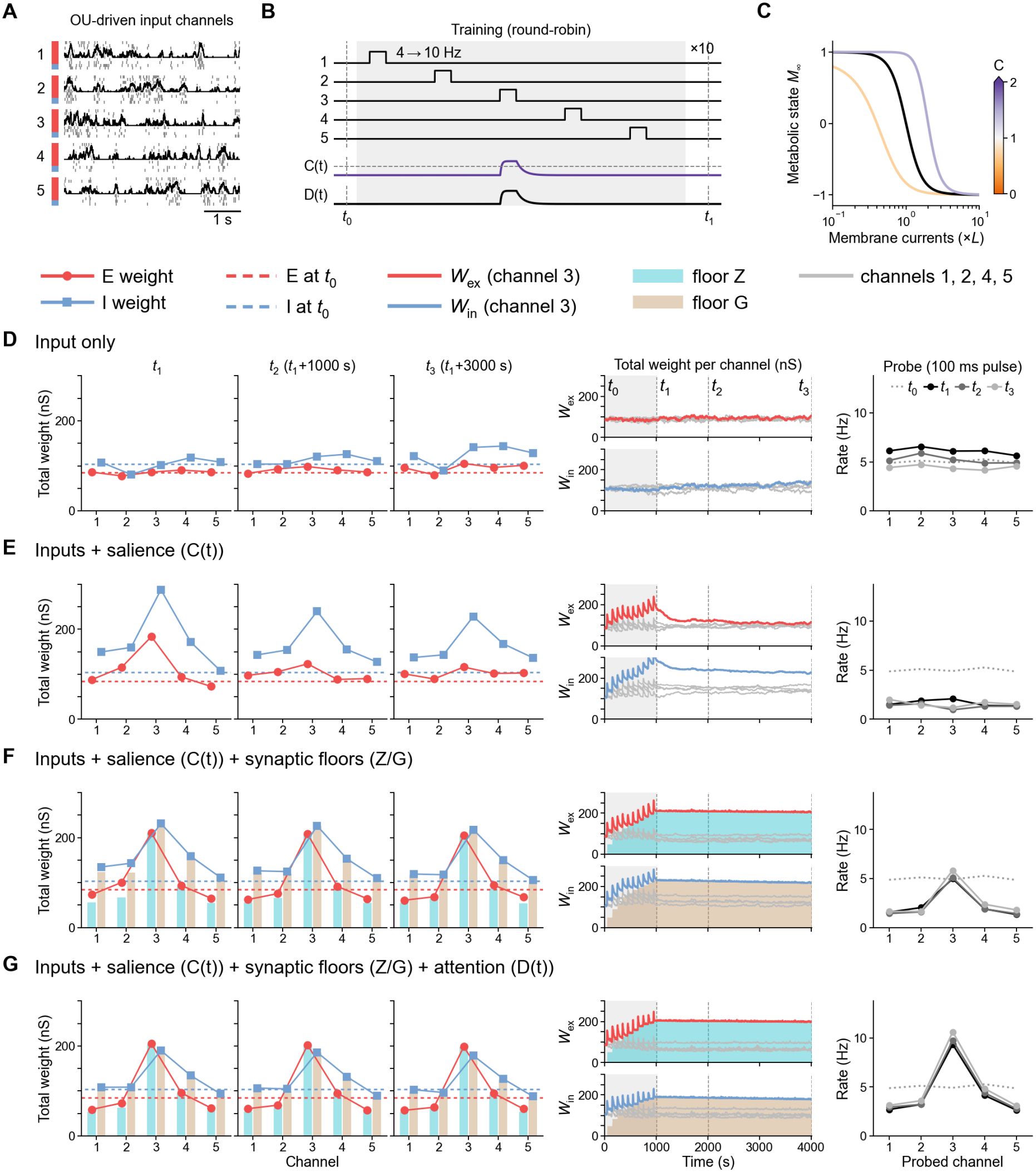
Salience, synaptic floors and attention together produce a lasting input preference. **A)** Five input channels (80E, red; 20I, blue), each driven by its own Ornstein–Uhlenbeck process (black; mean 4 Hz). **B)** From steady state (*t*_0_), each channel is stepped from 4 to 10 Hz for 5 s in turn (10 repetitions); salience (*C*(*t*); dashed, consolidation threshold) and attention (*D*(*t*)) accompany channel 3 only. Weights are measured at the end of training (*t*_1_) and 1000 s (*t*_2_) and 3000 s (*t*_3_) later. **C)** Salience shifts the metabolic trough of *M*_*∞*_ to larger membrane currents. **D–G)** Input alone (D), plus salience (E), synaptic floors (F) and attention (G). Left, total excitatory (red) and inhibitory (blue) weight per channel at *t*_1_–*t*_3_ (dashed, *t*_0_; bars, weight floors *Z*, cyan, and *G*, brown). Middle, total weight over time (channel 3 in colour, with its floors filled; grey shading, training). Right, output rate evoked by a 100-ms pulse to each channel, with weights frozen at *t*_0_–*t*_3_. Input alone leaves no preference (D); with salience alone, inhibition onto channel 3 stays high and the preference inverts (E); floors make the preference last, mainly by weakening responses to the other channels (F); attention amplifies the response to channel 3 (G). One of ten seeds shown (all seeds, Supp. Fig. 9).

We then paired stimulation of channel 3 with a salience signal *C*(*t*) that shifts the trough of *M*_*∞*_ towards larger input currents (Fig. 4C; Methods), emulating the action of a neuromodulator on the cell’s excitability and metabolism. During pairing, excitatory and inhibitory weights of channel 3 grew together. After pairing, the excitatory weights returned towards baseline, while inhibition of channel 3 remained elevated, so that no lasting preference formed (Fig. 4E).

To retain what was learned, i.e. keep excitatory synapses strong, we allowed the lower bound of each synapse to adapt. We modelled every synapse such that it carries a *weight floor, Z* at excitatory and *G* at inhibitory synapses. The weight floor rises towards the synaptic weight when the synapse was recently potentiated and *C* is elevated, and decays slowly otherwise (Methods, Eq. 16); synaptic weights cannot be lower than the weight floor. When we simulated the identical learning protocols with floors, they rose across all channels, nestling themselves against the strengths of their synapses, and as such they rose most for channel 3 synapses (Fig. 4F, cyan and brown bars). After pairing, the floors helped retain their excitatory and inhibitory weights, as expected. Channel 3 now featured the strongest synapses and evoked the largest response, but mainly because responses to the other channels fell to less than half their level at *t*_0_, while its own response rose only modestly (Fig. 4F).

Finally, we added a brief attentional signal *D*(*t*) that accompanied salience, lowering the ratio of learning rates *η*_in_*/η*_ex_ during each salient pulse, and thus shifting the net effect of plasticity from inhibition to excitation (Methods). With this addition, excitation of channel 3 now exceeded its inhibition: its response doubled (from *∼*5 to *∼*11 Hz) and the spontaneous rate returned close to its level at *t*_0_, while selectivity remained similar (2.9*±*0.2; at *t*_3_, Fig. 4G). Long-lasting potentiation of the neuron’s response to the trained channel thus required three ingredients: a salience signal that shifts the metabolic set-point, slowly decaying weight floors that protect potentiation from homeostasis, and an attention signal that favours excitatory over inhibitory plasticity. These transient effects can be mapped onto neuromodulatory action^58^ (Discussion).

### Salience and attention can store a selectively recallable assembly under MRSP

Memories are thought to be stored, at least in part, in the strengthened recurrent connections within assemblies of co-active neurons^1,13,21,59–62^. Under MRSP, such strengthening is not energy neutral: an assembly neuron that receives more excitation also spends more energy, and MRSP should weaken the neuron’s inputs, towards the metabolic set-point. We wondered if a network governed by MRSP (with weight floors and neuromodulatory control) could nevertheless learn an assembly from experience, maintain it, and recall it from a partial cue.

To test this, we started with a recurrent network of 10,000 neurons with 2% connectivity, which settled under MRSP (similar to Fig. 3, Methods), firing at about 5 Hz. In this network, we randomly assigned two non-overlapping sets of 500 excitatory neurons to assembly A or B (Fig. 5A, navy blue and orange rectangles). Each assembly received identical bursts of input in 20 trials; however, only assembly A received salience and attention alongside (Methods), and B served as a control. We tested recall, i.e., whether the memory was still present, by cuing a quarter of either assembly (125 neurons) and measuring the response of its un-cued neurons.

**Fig. 5.**
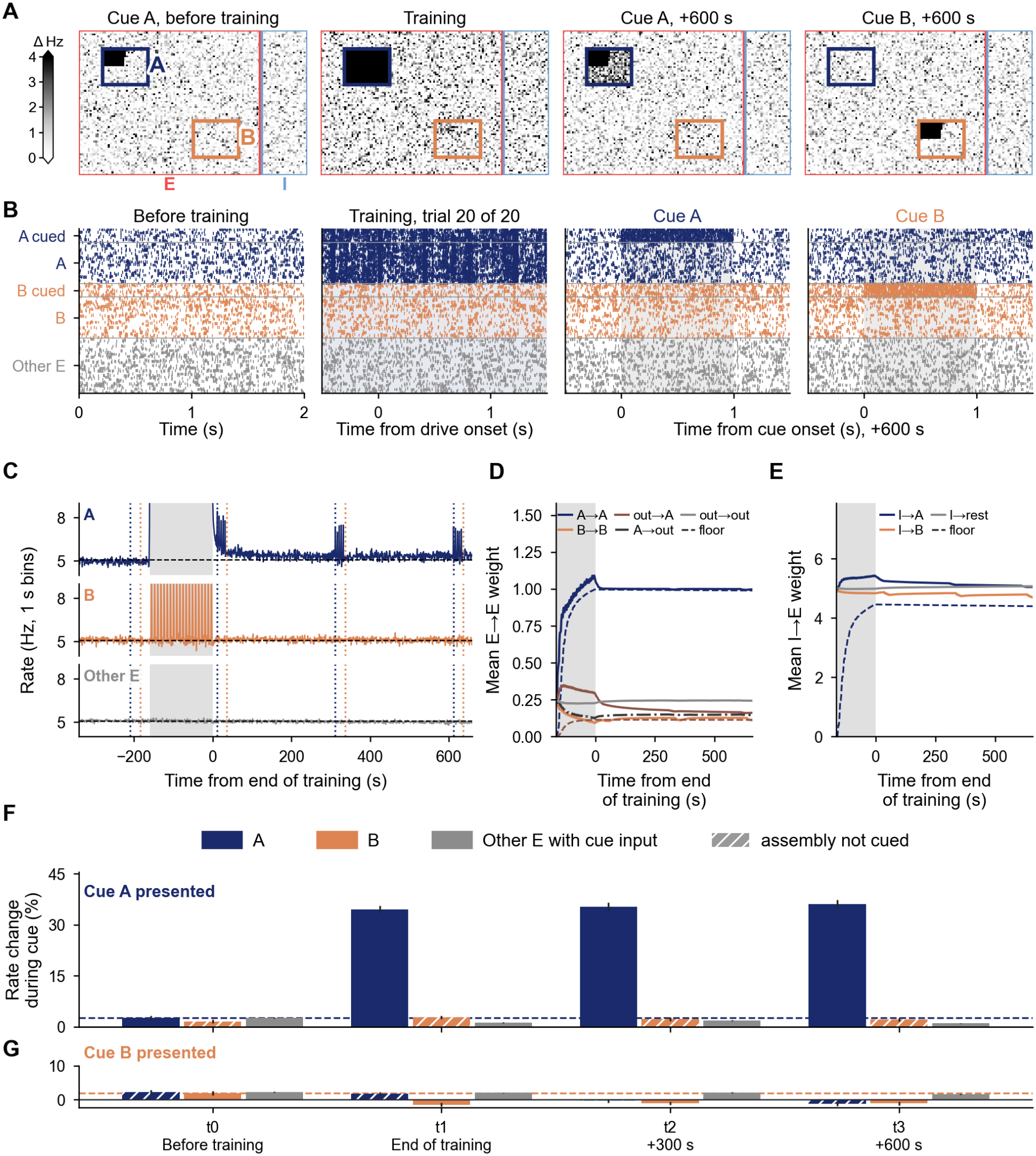
A memory learned with salience and attention is consolidated and selectively recalled. Recurrent network of 8,000 excitatory (E) and 2,000 inhibitory (I) neurons, settled for 1,000 s. Assembly A (500 E neurons) was trained in 20 trials of burst input paired with salience and attention; assembly B (500 E neurons) received the same input without either and serves as control. **A)** Change in firing rate from rest of E (red border) and I (blue border) neurons, during a cue to 25% of A before training, during training, and during cues to 25% of A or B 600 s after it. Rectangles: A (navy) and B (orange), cued neurons in the top left corner. **B)** Spike rasters before training, in the last training trial, and during cues to A and B at +600 s (1 in 3 neurons shown). Shading: training input or cue. **C)** Population rates of un-cued A and B neurons and of other E neurons. Grey: training (A peaks at 34 Hz, B at 11 Hz; cut off); dotted lines: cue onsets; dashed line: mean rate of other E neurons before training. **D, E)** Mean E*→*E (D) and I*→*E (E) weights (solid) and floors (dashed). Out, rest: E neurons outside A and B. **F, G)** Rate change of un-cued neurons during cues to A (F) and B (G; same scale), with weights frozen before training (*t*_0_), at its end (*t*_1_), and 300 (*t*_2_) and 600 s (*t*_3_) later (mean *±* s.e.m. across neurons). Grey: other E neurons with input from the cued neurons; hatched: assembly not cued; dashed line: cued assembly at *t*_0_. After training, a cue to A selectively reactivated the rest of A, whereas a cue to B did not reactivate B.

During training, the A*→*A weights rose almost fivefold, and because salience reached only A, their floors *Z* rose along with them, holding the weights in place afterwards (Fig. 5D, navy blue solid and dashed). B*→*B weights, which received the input alone, instead weakened during training and recovered only slightly afterwards (Fig. 5D, orange). MRSP compensated for the added excitation of A elsewhere, mainly by weakening the input from other excitatory neurons onto A (by 29% at 600 s), while inhibition onto A increased only slightly (by 4%; Fig. 5D,E). As a result, the un-cued A neurons fired only slightly faster at baseline than the rest of the network (Fig. 5C).

The silent memory of assembly A could be recalled nevertheless. To probe the network for recall, we briefly froze the weights and drove a quarter of either assembly to elevated firing rates. Before exposure to our learning protocol, the stimulus had negligible effect on the firing rates of the presumed assembly (both about +3%; Fig. 5F). After training, the same cue selectively reactivated the un-cued A neurons (about +35%; Fig. 5B,F), whereas a cue to B did not recruit the rest of B more than before training (Fig. 5G). This selective recall persisted for the 600 s tested, and appeared in all 15 runs (three networks, five assembly pairs each; Supplementary).

As for receptive fields before, the persistence of a memory depended on the synaptic weight floors we added to MRSP. Without them, the assembly was recalled equally well at the end of training, but faded quickly so that after 3,000 s memory recall failed (Supplementary).

Together, our results suggest that salience and attention allow MRSP to store an assembly from experience: floors keep the potentiated recurrent weights, while the rule redistributes the remaining input similar to heterosynaptic plasticity, so that the assembly is metabolically unremarkable at rest yet selectively retrievable from a partial cue.

## Discussion

Our model is a relatively modest reinterpretation of classic spike-timing models^2,48^. It retains the form of a two-factor rule—a presynaptic memory trace read out at the time of a postsynaptic spike—but the memory trace is computed with reference to the postsynaptic neuron’s metabolic state *M* . Because *M* is calculated with regard to a reference point, it can also be negative, signifying metabolic debt when a neuron uses more ATP than is currently produced. The plasticity rule can thus potentiate or depress synapses to make them draw more or less ATP in a given time. In other words, MRSP derives its direction of change from the neuron’s internal state.

Notably, MRSP works for excitatory and inhibitory synapses^63,64^, because it adjusts the metabolic load, regardless of a synapse’s effect on the membrane potential, changing recently active synapses to bring the metabolic load closer to its optimum. However, strengthening excitation will lead to increased activity and thus compounded cost, whereas strengthening inhibition will consume ATP without incurring additional spike costs, with an important consequence.

Without the postsynaptic spiking cost *q*, many combinations of excitatory and inhibitory synaptic weights can result in the *right* metabolic load such that *M* = 0. The additional cost of spiking constrains the relationship of excitatory and inhibitory weights as follows: Too much excitation will lead to disproportionately large spike costs. Consequently, *M*_post_ becomes negative, leading to the weakening of any active synapses until firing—and with it the aggregate spiking costs—decreases back to what the budget dictates. Conversely, too little excitation, or too much inhibition, will lead to quenched spiking; leading to the aggregate spike cost *qr* decreasing dramatically. Consequently, *M*_post_ turns positive, fires and weakens all synapses enough to guarantee stability. Under non-pathological conditions, the most easily attainable stable fixed point of this negotiation, given the uncertainty in network activity, is the balanced state (Supp. Fig. 3, 4, 6, 7).

As such, MRSP is homeostatic, keeping activity within a functional range much like earlier models of synaptic plasticity^11,65,66^. But where these models sense deviations from a firing set-point through intracellular Ca^2+^ and scale synapses to restore it^12,67–69^, our rule abides by a metabolic set-point: the ROS-minimising rate of ATP production that lies in the trough between the two mitochondrial extremes, *M*_post_ = 0^36,41^. *M*_post_ thus plays the part that Ca^2+^ plays in classical models^23,70^, or that the filtered membrane potential plays in voltage-based rules^8^. Firing-rate homeostasis then emerges as a consequence rather than a target: every threshold crossing commits the neuron to the ATP cost of restoring its ionic gradients, so a neuron held in its trough also holds its firing rate within a given range (Supp. Fig. 5).

Because *M*_post_ is computed primarily from the neuron’s own synaptic input and spiking, the rule requires no global signal from outside the cell. But since *M*_post_ also carries information of the total metabolic state, it can incorporate additional information that could stem from an extrinsic teaching, reward or attention signal. It can thus also emulate three-factor rules^9,10^, and, accordingly, we can introduce neuromodulatory gating as a shift in the set-point *M*_*∞*_, without changing the algorithmic logic of the rule. As such, MRSP defines another homeostatic objective of metabolic optimality, from which a diverse family of synaptic rules can emerge (Fig. 1F,G). This may be one reason the space of rules that reproduce cortical activity is so large and degenerate^25^: fits to a state-dependent observable need not converge.

Potentiation is self-limiting: every increase in weight pushes the neuron towards high turnover, into the FET-ROS regime, so synaptic growth is limited by its metabolic capacity without an explicit upper bound. The neuron’s two levers differ in what controls them: metabolic spiking is autonomous, akin to adjusting intrinsic excitability, whereas plasticity is network-dependent — a neuron determines when to pay for a spike, but a strengthened synapse draws on its ATP whenever the presynaptic partner fires. Strengthening a synapse therefore hands part of the neuron’s budget to the network, and the question becomes not only how much a neuron should spend, but to which partners it can afford to commit.

MRSP negotiates this commitment in three stages that act on the expressed weight *W* at successively slower timescales. A *trace* is laid down by each presynaptic spike, coloured by *M*_post_ at that moment, and read out when the postsynaptic neuron next fires, setting the direction of Δ*W* . This trace alone is no commitment: homeostatic pressure undoes it when the metabolic state shifts. Commitment is introduced by the *floor* variable. When a salience signal *C* is elevated, *traced*, recently active synapses raise their minimum floor weight as the synapse is strengthened — *Z* at excitatory and *G* at inhibitory synapses (Fig. 4). This is the only explicit bound on *W* in our rule, and it acts as a one-way ratchet: *W* can rise above the floor weight, but not fall below. The neuron thereby commits to those presynaptic partners that were active at the salient moment (both its excitatory partners and the inhibition that holds them in check), guaranteeing each a minimum share of its ATP budget for every presynaptic spike it receives. Note that if a neuron is pushed towards FETROS, it can only shed the weight above its floors. If further weakening is necessary, such (homeostatic) depression will fall on uncommitted synapses instead. In other words, heterosynaptic competition emerges in MRSP without a dedicated term.

Without renewed salience, floors decay, and commitments lapse on a second, slower timescale. On a third, much slower timescale, floors could become *embedded* in the extracellular matrix (*E*_*Z*_, *E*_*G*_): the synapse becomes effectively crystallised and past commitments are largely locked in. We formulate this stage for the sake of completeness (Methods) but do not implement it here; we expect it to act over very long timescales, as in sensory cortex^71,72^. Such embedding would, e.g., lower the threshold on *C* for re-consolidation and slow down the floor decay. From this perspective, a mature memory may then be viewed less as a stored pattern than as a standing allocation of the neuron’s energy budget.

These three stages relate to earlier models of synaptic plasticity^43,73–78^, but differ in that synaptic floors bound *W* from below rather than pulling it towards a reference^13,77^, so that they protect against metabolically driven depression without slowing new learning in excitatory and inhibitory synapses alike. Changes in neuromodulatory tone, and hence in *C*, act as the third factor of three-factor rules^79^ and, as in behavioural-timescale plasticity (BTSP)^80,81^, can operate over seconds rather than milliseconds.

We can project every variable of MRSP onto a plausible molecular counterpart (Fig. 6, Table I), most easily at excitatory synapses. There, the trace *T* corresponds to the net phosphorylation state of CaMKII at the postsynaptic site: Ca^2+^/calmodulin-dependent autophosphorylation^82^ in competition with opposing phosphatases such as calcineurin and PP1, so that *T >* 0 means kinase dominance and *T <* 0 phosphatase dominance. A presynaptic spike releases glutamate and admits Ca^2+^, which binds calmodulin and activates CaMKII; autophosphorylation then renders the kinase autonomous, so that its activity outlasts the Ca^2+^ transient that produced it. Because the twelve subunits of the holoenzyme phosphorylate one another, this activated state is held locally at the synapse after the spike has passed, decaying as phosphatases strip it — which is what the trace’s decay constant *τ*_*T*_ describes. When the cell next fires, the depolarisation and Ca^2+^ influx carried by the backpropagating action potential reach every synapse in a different state of phosphorylation, and their weights are updated accordingly. When the phosphatase arm has prevailed instead, it drives receptor removal rather than insertion. The coupling to metabolic state is then direct, because autophosphorylation is paid for in ATP: in the surplus regime, the kinase arm runs ahead and the trace is positive, while in debt, the phosphatase arm wins by default and the trace turns negative. *M*_post_ thus maps onto local metabolic signals: ATP level and redox state, which carry the sign, alongside ROS, which is elevated at both metabolic extremes and is therefore better placed to gate whether plasticity occurs than to determine the direction of change^83–85^. Δ*W* corresponds to the insertion or removal of AMPA receptors.

**Fig. 6.**
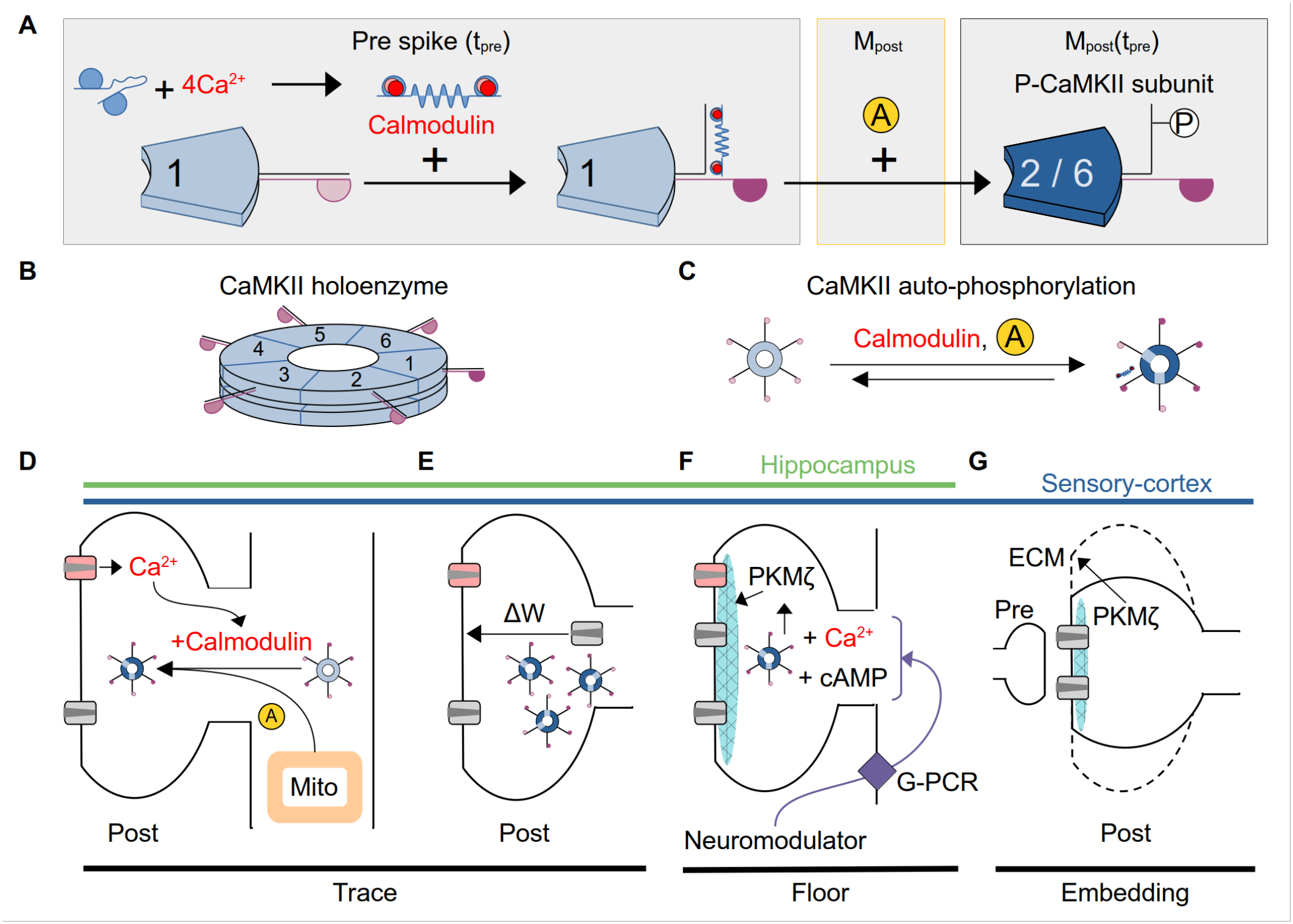
Variables of metabolically regulated plasticity map onto molecular cascades at excitatory synapses. **A)** At a presynaptic spike (*t*_pre_), Ca^2+^-calmodulin binds and activates a CaMKII subunit (1, light blue). The active subunit phosphorylates a neighbouring subunit (2 or 6, dark blue) at the cost of ATP (yellow, A), so that the phosphorylated subunit carries the postsynaptic metabolic state at that moment, *M*_post_(*t*_pre_), and outlasts the Ca^2+^-calmodulin signal. **B)** The CaMKII holoenzyme comprises two stacked hexameric rings (12 subunits); subunits of the top ring are numbered as in A. **C)** Ca^2+^-calmodulin and ATP drive reversible inter-subunit autophosphorylation (dark blue). **D, E)** Trace. Ca^2+^ entering the spine through NMDA receptors (pink) activates CaMKII, with ATP supplied by dendritic mitochondria (D). Phosphorylated CaMKII drives the insertion of AMPA receptors (gray), the weight change Δ*W* expressed when the postsynaptic neuron spikes (E). **F)** Floor. Neuromodulators acting through G-protein-coupled receptors (GPCR) raise cAMP (modelled as the salience signal *C*(*t*)) and intracellular Ca^2+^ (modelled as the attention signal *D*(*t*), which sets the learning rate). At a recently potentiated synapse, these signals and phosphorylated CaMKII together recruit PKM*ζ* (cyan), which traps AMPA receptors in the synapse and sets a floor below which the weight cannot fall. **G)** Embedding. Persistent PKM*ζ* promotes an extracellular matrix (ECM, dashed) that stabilises the spine over very long timescales (not simulated). Horizontal bars mark the stages proposed for hippocampus (D–F) and sensory cortex (D–G).

**Table I.**
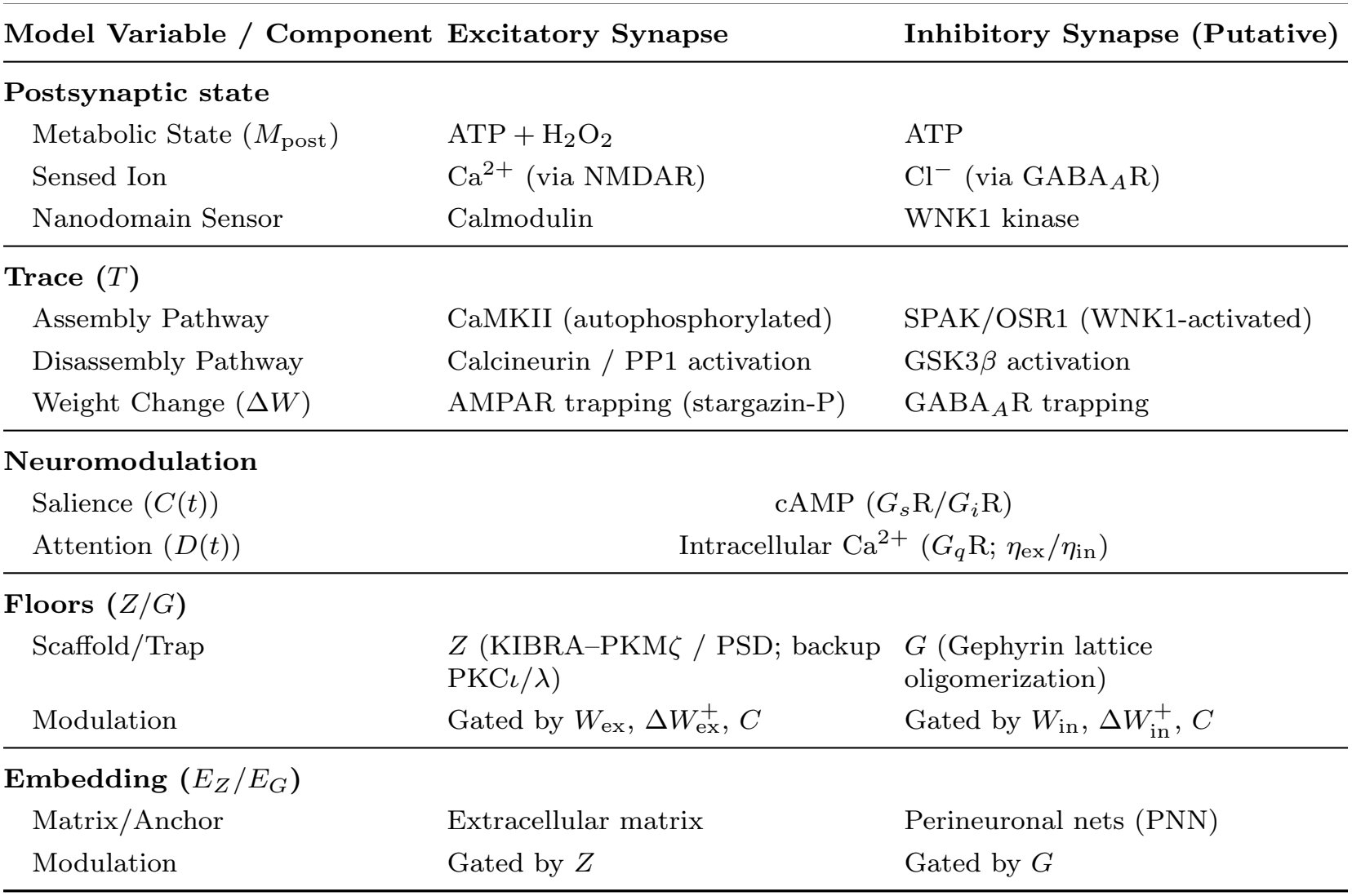
Molecular mapping of excitatory and inhibitory plasticity variables.

| **Model Variable / Component** | **Excitatory Synapse** | **Inhibitory Synapse (Putative)** |
|---|---|---|
| **Postsynaptic state** |  |  |
| Metabolic State (*M*<sub>post</sub>) | ATP + H<sub>2</sub>O<sub>2</sub> | ATP |
| Sensed Ion | Ca<sup>2+</sup> (via NMDAR) | Cl<sup>−</sup> (via GABA<sub>*A*</sub>R) |
| Nanodomain Sensor | Calmodulin | WNK1 kinase |
| **Trace (***T***)** |  |  |
| Assembly Pathway | CaMKII (autophosphorylated) | SPAK/OSR1 (WNK1-activated) |
| Disassembly Pathway | Calcineurin / PP1 activation | GSK3*β* activation |
| Weight Change (Δ*W*) | AMPAR trapping (stargazin-P) | GABA<sub>*A*</sub>R trapping |
| **Neuromodulation** |  |  |
| Salience (*C*(*t*)) | cAMP (*G*<sub>*s*</sub>R/*G*<sub>*i*</sub>R) |  |
| Attention (*D*(*t*)) | Intracellular Ca<sup>2+</sup> (*G*<sub>*q*</sub>R; *η*<sub>ex</sub>/*η*<sub>in</sub>) |  |
| **Floors (***Z*/*G***)** |  |  |
| Scaffold/Trap | *Z* (KIBRA–PKM*ζ* / PSD; backup PKC*ι*/*λ*) | *G* (Gephyrin lattice oligomerization) |
| Modulation | Gated by *W*<sub>ex</sub>, Δ*W*<sub>ex</sub><sup>+</sup>, *C* | Gated by *W*<sub>in</sub>, Δ*W*<sub>in</sub><sup>+</sup>, *C* |
| **Embedding (***E*<sub>*Z*</sub>/*E*<sub>*G*</sub>**)** |  |  |
| Matrix/Anchor | Extracellular matrix | Perineuronal nets (PNN) |
| Modulation | Gated by *Z* | Gated by *G* |

The salience signal *C* in our model could correspond to intracellular cAMP, raised by *G*_*s*_- and lowered by *G*_*i*_-coupled receptors, so that a given neuromodulatory event can move it in either direction. cAMP suits the role because, through PKA, it raises oxidative capacity, shifting the set-point, it suppresses PP1, tipping the kinase–phosphatase balance that carries the trace so that the same inputs leave larger tags, and helps to trigger the protein synthesis on which late-phase potentiation, and hence the floor, depends. Being cell-wide, cAMP cannot select a synapse on its own — selection comes from the trace, and the conjunction of a diffuse permissive signal with a synapse-specific tag follows the same logic as synaptic tagging and capture^73,76^. Similarly, the attention signal *D* could correspond to intracellular Ca_2_^+^, mobilized by *G*_*q*_-coupled receptors and gated by local release, so neuromodulation can tilt *η*_ex_*/η*_in_ either way.

The floor *Z* may correspond to PKM*ζ*-maintained potentiation: PKM*ζ* lacks an autoinhibitory regulatory domain and is constitutively active once synthesised^86–88^. Consequently it sustains an elevated level of AMPA receptor occupancy without further instruction — a constant minimum, which is what a floor on *W* is, rather than a force acting on it. Its synthesis requires recent activity together with neuromodulatory tone, matching the conjunction that raises *Z* in our rule^89^, while anchoring by KIBRA confines it to individual synapses^90^. Finally, embedding (not modelled) could correspond to stabilisation by the extracellular matrix^91^.

Inhibitory synapses can likely map onto an equivalent cascade, with chloride in place of calcium: the trace would there be carried by the chloride-sensing kinase WNK1 and its targets SPAK/OSR1, which adjust chloride homeostasis to GABA_A_ receptor activity^92,93^, though no phosphatase counterpart to calcineurin has been identified, leaving the sign of the inhibitory trace the least constrained part of the mapping. Oligomerisation of the gephyrin lattice could provide the floor *G*^94^, and perineuronal nets, which predominantly surround inhibitory interneurons, could contribute to its embedding^95^.

### Postdictions and Predictions

In our earlier work we predicted that metabolic perturbations would shift a neuron’s firing rate set-point^41^. Inhibiting dihydroorotate dehydrogenase (DHODH), a mitochondrial inner-membrane enzyme that passes electrons to the respiratory chain, does exactly that: it lowers the firing-rate set-point of hippocampal networks by reducing spare respiratory capacity rather than ATP level^96^ — in our terms, a reduction in the metabolic optimum *L*. In this work, the same metabolic perturbations also affect the synapse accordingly weakening or strengthening recently active synapses according to MRSP. Two further experimental findings already fit: *G*_*s*_-protein-coupled neuromodulation promotes potentiation in cortical STDP^97,98^, and spine structural plasticity requires locally stabilised dendritic mitochondria^99,100^. In line with these observations, we can add four more predictions.

1. **Mitochondrial control of STDP**. Raising the mitochondrial membrane potential optogenetically in the postsynaptic dendrite^101^ mimics a surplus (*M*_post_ *>* 0) and should shift STDP windows towards potentiation, whereas lowering it^102^ should shift them towards depression, at both excitatory and inhibitory synapses.
2. *G*_*s*_, *G*_*i*_ **and** *G*_*q*_ **divide retention from rate**. Elevating cAMP^103^ during pairing should raise both the STDP curve and retention, the potentiated synapses acquiring floors. Lowering it should lower the curve but not retention, since a floor already set does not fall with cAMP. Raising *G*_*q*_ tone should instead increase *η*_ex_*/η*_in_, without shifting where the timing rule crosses zero.
3. **Heterosynaptic depression spares committed synapses**. When a subset of inputs onto a neuron is potentiated under elevated cAMP, the other inputs should depress, in proportion to the neuron’s added metabolic load, whereas previously committed synapses should be spared.
4. **Excitatory and inhibitory floors dissociate in time**. After salience-paired learning, PKM*ζ* at excitatory synapses^90,104^ and gephyrin cluster size at inhibitory synapses^94^ should both rise on the same neurons, with the gephyrin signal rising later and returning to baseline sooner, reflecting a shorter floor decay constant, *τ*_*G*_ *< τ*_*Z*_, that prevents rigid inhibitory lock-in.

### Scope and Limitations

Our model rests on several simplifying assumptions. First, neurons are treated as points. Each synapse carries its own trace and floor (and, in principle, embedding), but all synapses read a single *M*_post_. We assume that this single metabolic state approximates the local one, because backpropagating action potentials carry the costs of somatic spiking into dendritic compartments, but this may be a simplifying assumption that does not hold.

Second, local energy demand and supply vary within dendrites^105–107^, and synapses within a dendrite interact. Both modelling^108,109^ and experimental^110–113^ work show that such synaptic interactions are substantial. This dendritic specificity can enable far richer computations^114^ than our model accommodates.

Third, we only considered a homogeneous population of neurons, whose per-spike costs and responses to salience were equal regardless of cell type. Neurons in fact differ in their set-points^115,116^, in their mitochondrial content and respiratory capacity^117–119^, even where different mechanisms yield indistinguishable plasticity profiles^24,25,120^. Accounting for these differences could explain the diversity of plasticity profiles^54,121^ and the broad distribution of firing rates across neurons^64,122,123^ observed experimentally.

Fourth, we do not model development. We assume that every synapse is already structurally formed, even at zero weight, so that growth from zero reflects changes in receptor expression rather than synaptogenesis, as at silent synapses^124^. We also omit developmental changes in inhibition, such as the postnatal shift in the GABA reversal potential^125^, which could further stabilise networks and make them more robust to the choice of synaptic learning rates.

Finally, we ignore presynaptic changes entirely, although they may play a substantial role, from short-term plasticity^126^ to the metabolic control of neurotransmitter release^127,128^. We also do not model spontaneous neurotransmitter release^129^. Rather than biological noise, miniature EPSP’s may discharge local metabolic pressure after early synaptogenesis, much as metabolic spikes do for the whole neuron^41^.

## Conclusion

Neurons must spend ATP at the rate their mitochondria produce it. Spending too little is as damaging as spending too much. MRSP is a cooperative way to manage the metabolic budget of an entire network. Even though a neuron cannot know which partners matter to the organism, neuromodulators may assign that credit, and in doing so, gate learning as a metabolic commitment to cooperate. If this is true, it is the mitochondria, by virtue of their ATP flux, that make fleeting moments into enduring memories.

## Acknowledgments

We would like to thank A. Fenton, J-P. Pfister, L. Abbott, C.J. Wierenga, E. Agnes, H. Sprekeler, L. Eilers, P. Bozelos, B. Confavreux, N. Condruz, I. Bulygin, S. Kesavabhotla, A. Vaze, D. Feitosa Tomé, M. Levy, T. Rabiichuk, M. Kania, Z. Harrington, D. Ljubotina and the rest of the Vogels Lab for discussions and feedback.

## Author contributions

CC and TPV conceived the study. CC developed and implemented the computational models and performed the simulations and analysis. TPV contributed to the analysis and interpretation of the results. CC produced the figures. CC and TPV wrote and edited the manuscript, and approved the final version of the manuscript.

## Code availability

All code for running the simulations and reproducing the analysis will be made available on GitHub: https://github.com/VogelsLab/MRSP upon publication.

## Methods

### Metabolically sensitive LIF neuron model

Our metabolically sensitive integrate-and-fire neuron is characterized by a time constant, *τ* = 20 ms, and a resting membrane potential, *V*_rest_=-60 mV, and a spike threshold, *V*_*θ*_=-50 mV. After each spike, the membrane potential is clamped at *V*_rest_ for a refractory period of *t*_ref_ (see below). To set the scale for currents and conductances in the model, we use a membrane resistance of 100 MΩ. In addition to the standard membrane currents (leak, excitatory, and inhibitory synaptic currents), we added a metabolic current, such that the membrane voltages are calculated as follows.

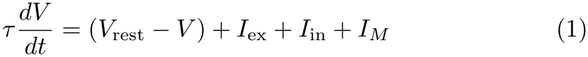

where

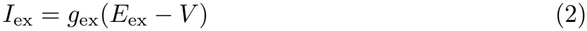

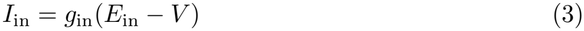

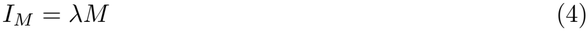

Reversal potentials are *E*_ex_ = 0 mV and *E*_in_ = *−*80 mV. The synaptic conductances *g*_ex_ and *g*_in_ are expressed in units of the resting membrane conductance. When a presynaptic neuron fires, the appropriate synaptic variable of its postsynaptic targets is increased: *g*_ex_ *← g*_ex_ + *W*_ex_ and *g*_in_ *← g*_in_ +*W*_in_ for an excitatory and inhibitory presynaptic neuron, respectively. Otherwise, these parameters obey the following equations:

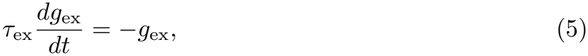

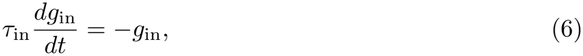

respectively, with *τ*_ex_ = 5 ms and *τ*_in_ = 10 ms. *I*_*M*_, the metabolic current, emulates the combined effect of several ion channels as a current injection of *λ* that is controlled by the cumulative metabolic signal *M* . Here *λ >* 0, and was set to 25 mV.

### Metabolism model

Following our earlier formulation^41^, we model the metabolic state of the neurons *M* as a proxy for the current *ATP* consumption rate,

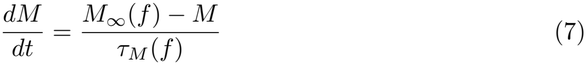

*M* largely depends on the steady-state metabolic consumption *M*_*∞*_ due to synaptic inputs *f*, as well as the spikes produced (see below), such that

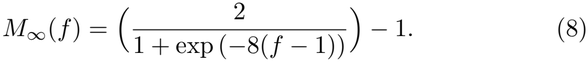

The temporal dynamics of *M* are governed by a characteristic time constant *τ*_*M*_

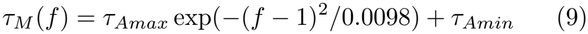

where *τ*_*Amax*_ = 1000 ms and *τ*_*Amin*_ = 300 ms, which both also depend on *f*, which is expressed as the fraction of synaptic inputs relative to its metabolic optimum *L*, as follows

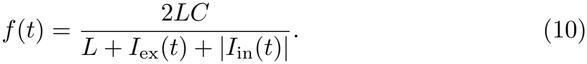

The optimal metabolic load number *L* represents the minimum ROS production and is set as a neuron-specific scalar drawn from a normal distribution with mean *µ* = 2 nA and standard deviation *σ* = 0.5 nA. |*I*_in_| is the absolute value of *I*_in_. *C*, the salience signal is set to its baseline *C*_basal_, and unless otherwise mentioned, is 1.

When the total input current (area between excitatory and inhibitory currents) *I*_ex_ + |*I*_in_| = *L, f* (*t*) = 1, and therefore *M*_*∞*_(*f* ) = 0. When a neuron receives less input than its metabolic optimum *L*, i.e., *I*_ex_ + |*I*_in_| *< L*, then *f* (*t*) *>* 1 and *M*_*∞*_(*f* ) *>* 0. Conversely, when the neuron receives much larger input than its optimum, i.e., *I*_ex_ +|*I*_in_| *> L, f* (*t*) *<* 1 and *M*_*∞*_(*f* ) *<* 0.

In addition to synaptic inputs, *M* is also affected by spikes. To model this, we apply per-spike depletion in the metabolic state: *M* = *M − q* after each spike, where *q* = 0.1 and *t*_ref_ = (5 *−* 3*M* ) ms, capturing metabolic spike adaptation.

### Metabolically Regulated Plasticity

We formulate our plastic learning framework from the perspective of the postsynaptic neuron, where *W*_*i*_ denotes the synaptic weight associated with the *i*-th presynaptic input. The metabolically regulated plasticity rule operates as follows:

When presynaptic neuron *i* fires at time *t* = *t*_pre_, its synapse-specific metabolic eligibility trace *T*_*i*_ is updated by the current postsynaptic metabolic state *M*_post_(*t*_pre_):

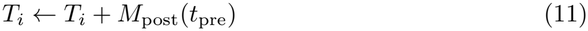

The trace *T*_*i*_ resides at the synapse (post) and decays exponentially toward zero with a time constant *τ*_*T*_ according to:

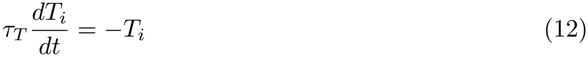

Finally, when the postsynaptic neuron fires at time *t* = *t*_post_, the accumulated value of each trace *T*_*i*_(*t*_post_) is read out to update the corresponding synaptic weight, with a learning rate *η* as follows:

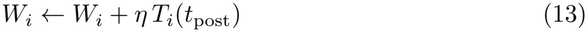

This rule applies to both excitatory and inhibitory synapses, differing only in their respective learning rates (*η*_ex_ and *η*_in_) where specified.

### Input Channels

Five input channels of 80 excitatory and 20 inhibitory Poisson neurons (refractory period 5 ms) project to a single postsynaptic neuron through plastic synapses initialised at zero (*η*_ex_ = 0.01, *η*_in_ = 0.1). All inputs fire at a mean rate of 4 Hz. Each channel’s rate is set by its own Ornstein-Uhlenbeck process (*τ*_OU_ = 100 ms, *σ*_OU_ = 10 Hz, rectified, offset chosen to give 4 Hz), shared by the channel’s excitatory and inhibitory inputs; in the control, all inputs are independent Poisson trains (Supp. Fig. 1). Simulations ran for 20,000 s. Within-channel cancellation was measured as *σ*(*I*_ex,*k*_ + *I*_in,*k*_)*/σ*(*I*_ex,*k*_) in 5 s windows; values below 1 indicate that inhibition tracks the channel’s own excitation. Correlations between *I*_ex,*k*_ and *−I*_in,*l*_ for all pairs of input channels used 0.1 s samples after 300 s. Correlation *r* and regression slope of *−I*_in,*k*_ on *I*_ex,*k*_ used 0.5 s means over the same period, computed per channel and averaged over input channels.

To test unequal inputs, we repeated the OU simulation with channels of 50, 100, 200, 100 and 50 inputs (80% excitatory), or with channel 3 at a mean rate of 7 Hz (Supp. Fig. 2); weights and currents were averaged over the last 5,000 s. Sweeps (50,000 s, 5 seeds) varied *η*_in_*/η*_ex_ (1–12) with *N*_ex_*/N*_in_ (1–5), driven by an OU-process (Supp. Fig. 3) or directly by independent Poisson input (Supp. Fig. 4).

### Recurrent Network

A network of 1000 neurons (800 E, 200 I; neuron model and plasticity rule as above) was connected at random with probability *p* = 0.02. All connections (E*→*E, E*→*I, I*→*E, I*→*I) were plastic, starting from zero, with learning rates set by the presynaptic type (*η*_ex_ = 0.01, *η*_in_ = 0.06). Set-points *L* were drawn from *N* (200, 50) mV. With no external input, *M* approaches 1, and the metabolic drive (*A*_max_*M* ) brings neurons above threshold, so activity arises within the network. Simulations ran for 100,000 s. To test the role of *L*, we repeated the simulation with *L* drawn from *N* (300, 50), *N* (300, 75) and *N* (300, 100) mV, with identical connectivity and each neuron keeping its rank in *L* (Supp. Fig. 5).

Weights were saved every 1,000 s and at 10, 100, 300 and 500 s; spikes, and *I*_ex_, *I*_in_ and *M* of 20 E and 5 I neurons (1 ms samples), were recorded in the 10 s before each. E/I balance was measured per recorded E neuron as the ratio of mean |*I*_in_| to mean *I*_ex_, the correlation of *I*_ex_ and |*I*_in_|, and the cancellation index 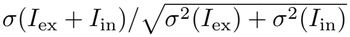 (1, independent; 0, complete cancellation), and reported as medians. Sweeps (50,000 s, 1 seed) varied *η*_in_*/η*_ex_ (1–12) with *N*_ex_*/N*_in_ (1–5) (Supp. Fig. 6) or *p* (0.015–0.05) (Supp. Fig. 7); measures were averaged over the last 10,000 s.

### Receptive Field Formation

To study how a lasting input preference forms, a single postsynaptic neuron (post; neuron model and plasticity rule as above) received background input from five input channels of 80 excitatory and 20 inhibitory neurons (500 plastic synapses). As in Fig. 2, each channel *k* was driven by its own Ornstein–Uhlenbeck process *x*_*k*_ (*τ*_OU_ = 100 ms, *σ*_OU_ = 10 Hz, rectified, offset chosen to give 4 Hz). During a training pulse, a constant drive was added to one channel so that its inputs fired at 10 Hz on average for 5 s. For each seed, the input spike trains were generated once and replayed in all four conditions below, so that conditions differed only in the ingredients added.

Simulations started at steady state (*t*_0_ = 0): every excitatory and every inhibitory synapse was set to the settled mean weight of the same network under background input alone (Supp. Fig. 3; *N*_ex_*/N*_in_ = 4, *η*_in_*/η*_ex_ = 6, 84.9 and 103.9 nS per channel), and *M* to its settled mean (*−*0.07). input channels 1–5 were then pulsed in turn (round robin; onsets 20 s apart) for 10 rounds (1,000 s), followed by 3,000 s of background input. Weights were averaged over 10 s windows ending at the end of training (*t*_1_, 10 s after the last pulse) and at *t*_2_ = *t*_1_ + 1,000 s and *t*_3_ = *t*_1_ + 3,000 s. We also included a control setup when only channel 3, is preferentially pulsed, and yet no lasting preference is formed (Supp. Fig. 8).

#### Salience

Each channel-3 pulse was paired with a salience signal *s*(*t*) (*s* = 1 for 5 s from 0.1 s after pulse onset, 0 otherwise), which changed *C* (Eq. 10) as follows:

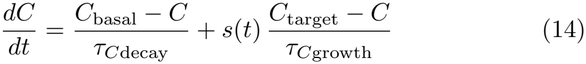

with *C*_basal_ = 1, *C*_target_ = 3, *τ*_*C*decay_ = 2 s and *τ*_*C*growth_ = 0.5 s; during the signal, *C* settles at 2.6.

#### Attention

The same signal drove an attention variable *D*, which shifted plasticity from inhibition to excitation by the same factor:

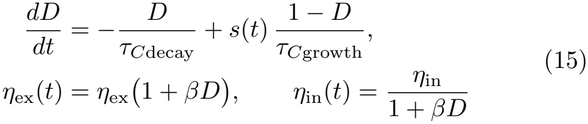

with *β* = 0.08. *D* peaks at 0.8, so that during a salient pulse *η*_in_*/η*_ex_ falls from 6 to 5.3. Because *D* shares the kinetics of *C, D* = (*C − C*_basal_)*/*(*C*_target_ *− C*_basal_); it is modelled separately so that salience and attention can be switched on independently.

#### Ingredient ladder

For each seed we ran four simulations, each adding one ingredient: (i) input only (round-robin pulses, no *C* or *D*); (ii) + salience (*C*); (iii) + synaptic floors (see *Synaptic Weight Floor* below); and (iv) + attention (*D*). Learning rates were *η*_ex_ = 0.01 and *η*_in_ = 0.06.

#### Probe

To read out selectivity, copies of the post neuron with weights frozen at *t*_0_–*t*_3_ received identical Poisson input (4 Hz, 5 ms refractory period, no OU modulation), with *C* clamped at *C*_basal_, *D* = 0 and *M* free to evolve. Each channel was pulsed to 10 Hz for 100 ms, separated by 1.5 s, in a shuffled order for 500 trials. The evoked rate is the mean output rate during pulses of each channel. Selectivity is the evoked rate to channel 3 divided by the mean of the other input channels, normalised by the same ratio at *t*_0_ (which is 1 up to probe noise, since all input channels start equal); we report mean *±* SD over ten seeds (Supp. Fig. 9).

### Synaptic Weight Floor

In addition to metabolically regulated synaptic weight changes, we model synapse-specific weight minima (*Z* for excitatory and *G* for inhibitory synapses) in excitatory neurons that lock neurons into baseline metabolic expenditures; we formalise the consolidation of this synaptic floor *Z* as a multi-gated process:

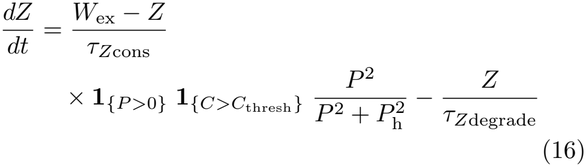

*Z* grows toward the current synaptic weight *W*_ex_ with a consolidation time constant *τ*_*Z*cons_ when two conditions are simultaneously met: the synapse carries a synaptic tag of recent net potentiation (*P >* 0), and its salience (*C*) level is favourable (*C > C*_thresh_). These conditions correspond to synaptic tagging and the neuromodulatory gating for behaviorally relevant inputs, respectively, in analogy to synaptic tagging and capture^73,76^. In the equation, these two conditions are denoted by the indicator functions **1**_*{·}*_, which equal 1 when the condition is satisfied and 0 otherwise.

The synaptic tag *P* is a slow, synapse-specific record of recent weight change. At each weight update, it accumulates the resulting change, *P ← P* + Δ*W*_ex_, and between updates it decays toward zero with time constant *τ*_*P*_ . Because potentiation and depression both enter the tag, a synapse is tagged only when its potentiation over roughly the preceding minute outweighs its depression, and later depression erases the tag. To promote continuous tag-dependent growth, the growth rate of *Z* is scaled by a Hill function of the tag, 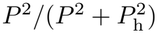, which preferentially favours strongly tagged synapses, with half-activation tag *P*_h, ex_.

When positive gating is absent or insufficient to offset decay, *Z* passively decays toward zero with a time constant *τ*_*Z*degrade_. To ensure that this weight minimum is enforced, even if metabolically unfavourable, following each postsynaptic spike (at *t* = *t*_post_), the synaptic weight update is now given by:

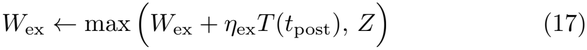

Analogous to excitatory weight minima, we model inhibitory weight minima *G* using characteristic consolidation (*τ*_*G*cons_) and degradation (*τ*_*G*degrade_) time constants. To ensure that inhibitory weight minima do not dominate excitatory weight minima, we set *τ*_*G*cons_ *> τ*_*Z*cons_ and *τ*_*G*degrade_ *< τ*_*Z*degrade_. The growth of *G* follows the same gating conditions as *Z*. It requires a positive synaptic tag at the inhibitory synapse (*P >* 0), which accumulates Δ*W*_in_ with the same time constant *τ*_*P*_, and elevated salience (*C > C*_thresh_). Its growth is modulated by the same Hill function, with the half-activation tag *P*_h, in_.

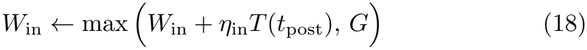

In all simulations, floors consolidated with *τ*_*Z*cons_ = 5 s and *τ*_*G*cons_ = 10 s and decayed with *τ*_*Z*degrade_ = 10^5^ s and *τ*_*G*degrade_ = 5 *×* 10^4^ s, with *τ*_*P*_ = 60 s and *C*_thresh_ = 2. Because floors grow only while *C > C*_thresh_, consolidation advances only during salience; we therefore chose short *τ*_*Z*cons_ and *τ*_*G*cons_, so that floors could consolidate within a brief training period. The half-activation tags were *P*_h,ex_ = 0.05 and *P*_h,in_ = 0.065 for the receptive field formation study, and *P*_h,ex_ = 0.35 and *P*_h,in_ = 0.15 for the memory formation and recall study (below).

### Memory formation and recall

#### Network

A recurrent network of 10,000 neurons (8000 E, 2000 I; neuron model and plasticity rule as above) was connected at random with probability 0.02, with set-points *L* drawn from *N* (200, 50) mV. Throughout settling, training and recall, each neuron received constant, non-plastic background excitation, equivalent to 200 independent Poisson inputs at 1.5 Hz with weight 0.3. From uniform weights (*w*_ex_ = 0.3, *w*_in_ = 5), the network settled for 1,000 s with all recurrent synapses plastic and *η*_in_*/η*_ex_ = 6, reaching asynchronous firing at about 5 Hz. No salience signal was applied during settling, so *C* = *C*_basal_ and all floors were zero at its end.

#### Assemblies

Two non-overlapping assemblies, A and B, of 500 E neurons each were drawn at random; of 20 draws, we kept the pair best matched in mean internal, input and output E*→*E weight and in number of internal synapses. The cue of each assembly was a random 125 of its neurons (25%). An A neuron received on average 10 synapses from the other A neurons, and 91% of the un-cued A neurons received at least one synapse from the cue.

#### Protocol: training

After a 100 s warm-up and a first test block, training consisted of 20 trials, 8 s apart. In each trial, every A neuron received bursts of four voltage kicks (30 mV, 5 ms apart) every 0.4 s for 2 s, with the onset of each burst jittered by up to 5 ms per neuron. The salience signal was on (*s*(*t*) = 1) from 1 s before to 2 s after the onset of the drive and reached A neurons only, where *C* rose towards *C*_target_ = 4 (*τ*_*C*growth_ = 0.5 s, *τ*_*C*decay_ = 2 s), with *D* following the same time course (*β* = 0.08). B received the same drive 4 s after A, without salience, and served as an input-only control. *C*_thresh_ = 2, *τ*_*P*_ = 60 s, and the half-activation tags were *P*_h,ex_ = 0.35 and *P*_h,in_ = 0.15. Since *C* exceeded *C*_thresh_ only in A, only synapses onto A could consolidate.

#### Protocol: test blocks

Test blocks were run before training and 0, 300 and 600 s after it, with plasticity on. Each block began with a rest window (30 s before training, 10 s after), followed by 5 cues to A and then 5 to B, 5 s apart. During a cue (1 s), each cue neuron received independent Poisson voltage kicks (40 Hz, 30 mV). Rate maps show the rate of each neuron averaged over the 5 cues, minus its rate in the rest window of the same block; the training map shows *−*0.5 to 1.5 s around the onset of the drive in the last trial, minus the rest window before training.

#### Protocol: recall

Because cues in the test blocks can themselves change the weights, we measured recall with frozen weights. Weights were saved immediately before training (*t*_0_), at its end (*t*_1_), and 300 (*t*_2_) and 600 s (*t*_3_) later, each time before the test block. For each saved state, the network was rebuilt with plasticity and floors off (*C* = *C*_basal_, *D* = 0, *M* free), settled for 20 s, and cued 60 times per assembly, as in the test blocks but with cues to A and B interleaved in random order, 3 s apart. The response of a neuron was its rate during the cue minus its rate in the preceding 1 s, averaged over cues; we report the mean *±* s.e.m. over the un-cued neurons of A and of B, and over non-assembly E neurons receiving at least one synapse from the cue neurons, as a percentage of the mean rate of each group just before the cue (0.2 s).

For the un-cued A neurons, *recall* is their response to cue A minus that of the other E neurons, and *spec A* is their response to cue A minus to cue B; spec B is defined likewise. *Runs and controls*. We ran the protocol 15 times (3 network seeds *×* 5 assembly draws). Fig. 5 shows a representative run (network seed 22, assembly draw 1), close to the average in recall, specificity and weights; Supp. Fig. 10 shows all 15. For one assembly pair per network, we repeated the protocol without floors (consolidation off, all else identical), with *P*_h,in_ = 0.05 or 0.3, and, with and without floors, with the last test at 3,000 s instead of 600 s (Supp. Fig. 11).

### Embedding Memories

Without renewed salience, floors decay (Eq. 16), but the extracellular matrix (ECM) can protect them, and its expression differs between brain regions. We formulate this embedding stage for completeness but do not implement it here. As observed in the sensory cortex following maturation, the ECM and PNNs restrict synaptic plasticity. Consequently, their dynamics may govern memory reactivation and spine regrowth, making them compelling candidates for mediating very-long-term memory storage and recall.

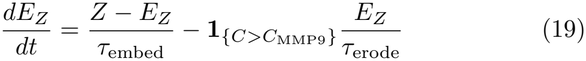

Here, *E*_*Z*_ represents the local spine-specific extracellular matrix, which tracks the synaptic weight floor *Z* with a long time constant, *τ*_embed_ *>* 10^4^ s. This matrix protects the floor, slowing its decay and easing its re-consolidation, so that past commitments are largely locked in. It can be degraded only when cAMP levels (*C*) exceed the threshold required to activate matrix metalloproteinase-9 (*C*_MMP9_), as defined by the indicator function above. When triggered, matrix erosion occurs rapidly with a time constant *τ*_erode_. We refine the equation for the synaptic floor *Z* as follows:

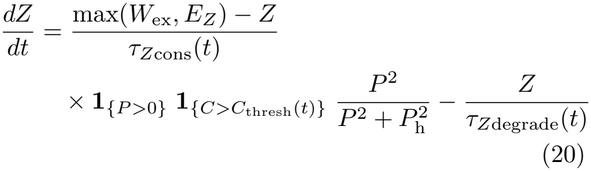

Here, the synaptic weight floor *Z* tracks either the current excitatory synaptic weight *W*_ex_ under naïve conditions or the floor previously embedded in *E*_*Z*_. Lastly, the extracellular matrix *E*_*Z*_ itself can modulate re-consolidation of the floor according to:

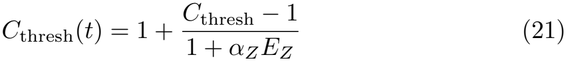

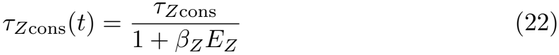

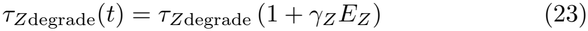

where *C*_thresh_(*t*) is the dynamic *C* threshold required to elevate the weight floor *Z*. In the absence of embedding (*E*_*Z*_ = 0), all three quantities take their baseline values. As *E*_*Z*_ grows, *C*_thresh_(*t*) decreases toward resting *C* (*C*_basal_ = 1) but never below it, so embedding eases re-consolidation without making it automatic. Likewise, as *E*_*Z*_ grows, *τ*_*Z*cons_(*t*) decreases, accelerating the growth of *Z*, and *τ*_*Z*degrade_(*t*) increases, slowing its decay. The non-negative scaling factors *α*_*Z*_, *β*_*Z*_, and *γ*_*Z*_ determine the magnitude of these effects at excitatory (*e*) synapses. We assume that inhibitory synapse embedding (*E*_*G*_) acts on the inhibitory weight floor *G* through analogous dynamics governed by inhibitory-specific parameters *α*_*G*_, *β*_*G*_, and *γ*_*G*_.

## Supplementary Materials

### Balance across input ratios and learning rates

We varied the ratio of excitatory to inhibitory inputs (*N*_ex_*/N*_in_ = 1–5) and the ratio of their learning rates (*η*_in_*/η*_ex_ = 1– 12) in the feedforward model of Fig. 2: one postsynaptic neuron, five input channels of 100 inputs, weights starting at zero (Supp. Fig. 3 and 4; panel letters below refer to both). The E and I inputs of each channel shared one OU-modulated rate, or every input fired an independent Poisson train; the mean rate was 4 Hz in both cases. Runs lasted 50 000 s, and values are means over five seeds.

#### Global balance

Over most of the grid, both inputs led to global balance. With Poisson input (25 of 35 cells), |*I*_in_|*/I*_ex_ = 0.94–1.03 (Q), the load settled at 0.94–1.03 *L* (D) and *M* near zero (*−*0.02 to *−*0.01; C); the output fired at 0.3–3.9 Hz (A). With OU input (24 cells), balance was slightly excitation-dominated (|*I*_in_|*/I*_ex_ = 0.80–0.96, Q; net current +0.03 to +0.09 nA, O), *M* settled below zero (*−*0.04 to *−*0.41; C) and the output fired at 0.2–13 Hz (A), a median of six times faster than with Poisson input in the same cell.

#### Detailed balance

Only OU input produced detailed balance. The E and I currents of the same channel were correlated (*r* = 0.82–0.92 in balanced cells; S), whereas those of different input channels were not (|*r*| *≤* 0.02); the excess of same-channel over other-channel correlation was 0.77–0.92 in all 35 cells (T). With Poisson input, this excess was zero (within *±*0.01) in every cell. Pathway-specific cancellation therefore requires that the inputs of a pathway fluctuate together; neither the input ratio nor the learning rates produce it.

#### Failure modes

Balance fails at both ends of the inhibitory plasticity drive *D* = (*N*_in_*/N*_ex_)(*η*_in_*/η*_ex_). *E dominance* (large *N*_ex_*/N*_in_, small *η*_in_*/η*_ex_): inhibition lags excitation (|*I*_in_|*/I*_ex_ = 0.12–0.54; Q), the output fires at 24–33 Hz (A) and the load stays far below *K* (0.17–0.44 *K*; D). This regime extends to *D ≤* 0.25 with Poisson input and to *D ≈* 0.8 with OU input. *I dominance* (*N*_ex_*/N*_in_ *≤* 2, large *η*_in_*/η*_ex_): the output falls silent (*≤* 0.09 Hz; A). With Poisson input, inhibition outweighs excitation (|*I*_in_|*/I*_ex_ up to 3.2; Q); with OU input, E and I stay matched but overshoot the set-point (load 1.58–1.87 *K*, D; *M ≈ −*0.4, C). As plasticity requires postsynaptic spikes, the weights then stop changing.

#### Convergence

With Poisson input, total weights in balanced cells drifted by less than 0.1% (E) and 1% (I) per 1000 s over the last 5000 s (H, L). With OU input they drifted by 0.2–1.0% (E) and 0.5–2.0% (I) per 1000 s, in directions that differed between seeds, consistent with a slow joint wandering of E and I weights rather than continued learning.

### Perpetual stability and the determinants of firing-rate variance

Over the full parameter range we examined, the recurrent network remained stable for the entire 10^5^ s we simulated, with no runaway excitation and no metabolic collapse (Supp. Fig. 5A,B). Across a grid of normally distributed metabolic set-points, varying both the population mean *L*_*µ*_ and its spread *L*_*σ*_, population activity stayed in the asynchronous irregular regime (CV_ISI_ *>* 1; Supp. Fig. 5D,E). Individual firing rates were only weakly predicted by a neuron’s own metabolic set-point (*ρ ≈* 0.2–0.5; Supp. Fig. 5C,F), indicating that the set-point acts as a gate on whether a neuron fires at all rather than as a dial that sets how fast it fires.

**Supp. Fig. 1.**
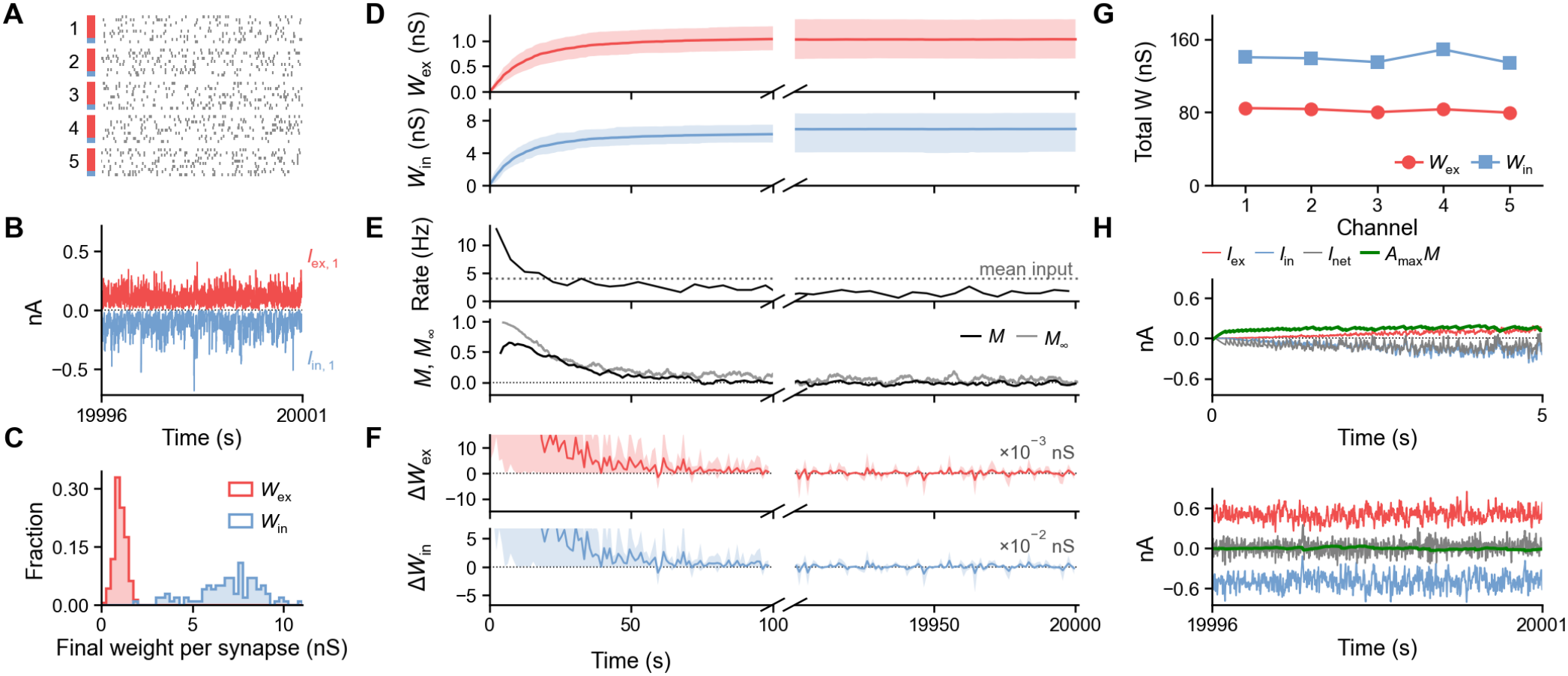
With independent Poisson inputs, metabolically regulated plasticity converges without pathway-specific balance. As Fig. 2, but each of the 80 excitatory and 20 inhibitory inputs per channel fires as an independent Poisson train (4 Hz, 5 ms refractory period). **D–F**: first and last 100 s of 20,000 s. *g*_L_ = 10 nS. **A)** Spikes of 8 excitatory and 2 inhibitory inputs per channel, last 5 s. **B)** channel-1 excitatory and inhibitory currents fluctuate independently. **C)** Final weights per synapse. **D)** Mean weight per synapse (shaded: 10th–90th percentiles). **E)** Postsynaptic rate (dotted: mean input rate); metabolic state *M* (black) converges to its set-point, below *M*_*∞*_ (gray). **F)** Weight changes per second shrink but persist. **G)** Total excitatory (circles) and inhibitory (squares) weight per channel. **H)** Excitatory (red), inhibitory (blue), net (gray) and metabolic (green) currents, first and last 5 s.

**Supp. Fig. 2.**
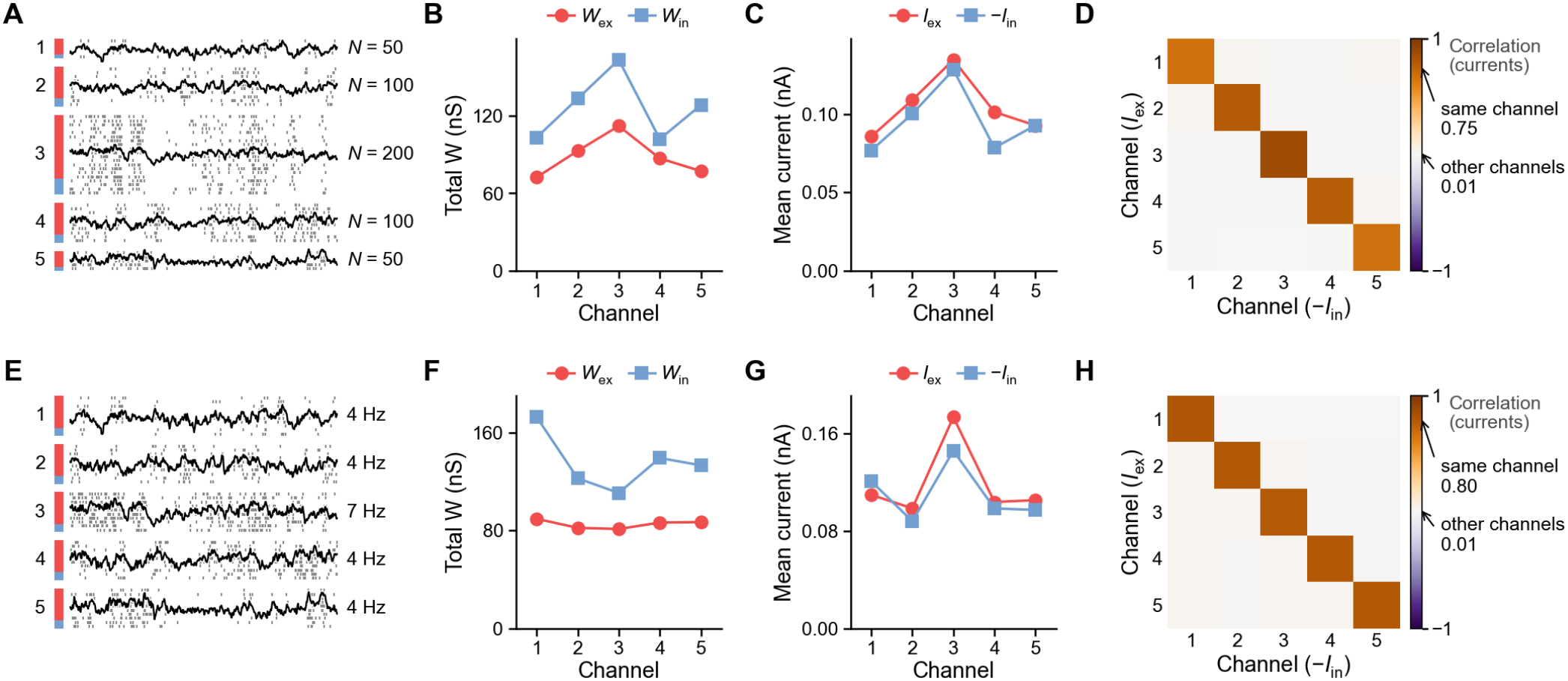
Detailed balance emerges despite differences in input number or rate. As Fig. 2, with the same OU processes, but with channels of unequal size (**A–D**; *N* inputs, 80% excitatory; mean rate 4 Hz) or unequal mean rate (**E–H**; 100 inputs per channel). Weights and currents: mean over the last 5,000 s. **A, E)** Input spikes and OU drive (black), last 5 s; rows are proportional to channel size. **B, F)** Total excitatory (circles) and inhibitory (squares) weight per channel. Weights grow less than in proportion to channel size (B), and excitatory weights are similar across rates (F). **C, G)** Excitatory and inhibitory current per channel. channel 3 receives the largest currents, and inhibition follows excitation in every channel (|*I*_in_|*/I*_ex_ = 0.78–1.00 in C, 0.84–1.10 in G). **D, H)** Correlation of excitatory and inhibitory currents across channels: high within, absent between channels. One seed.

**Supp. Fig. 3.**
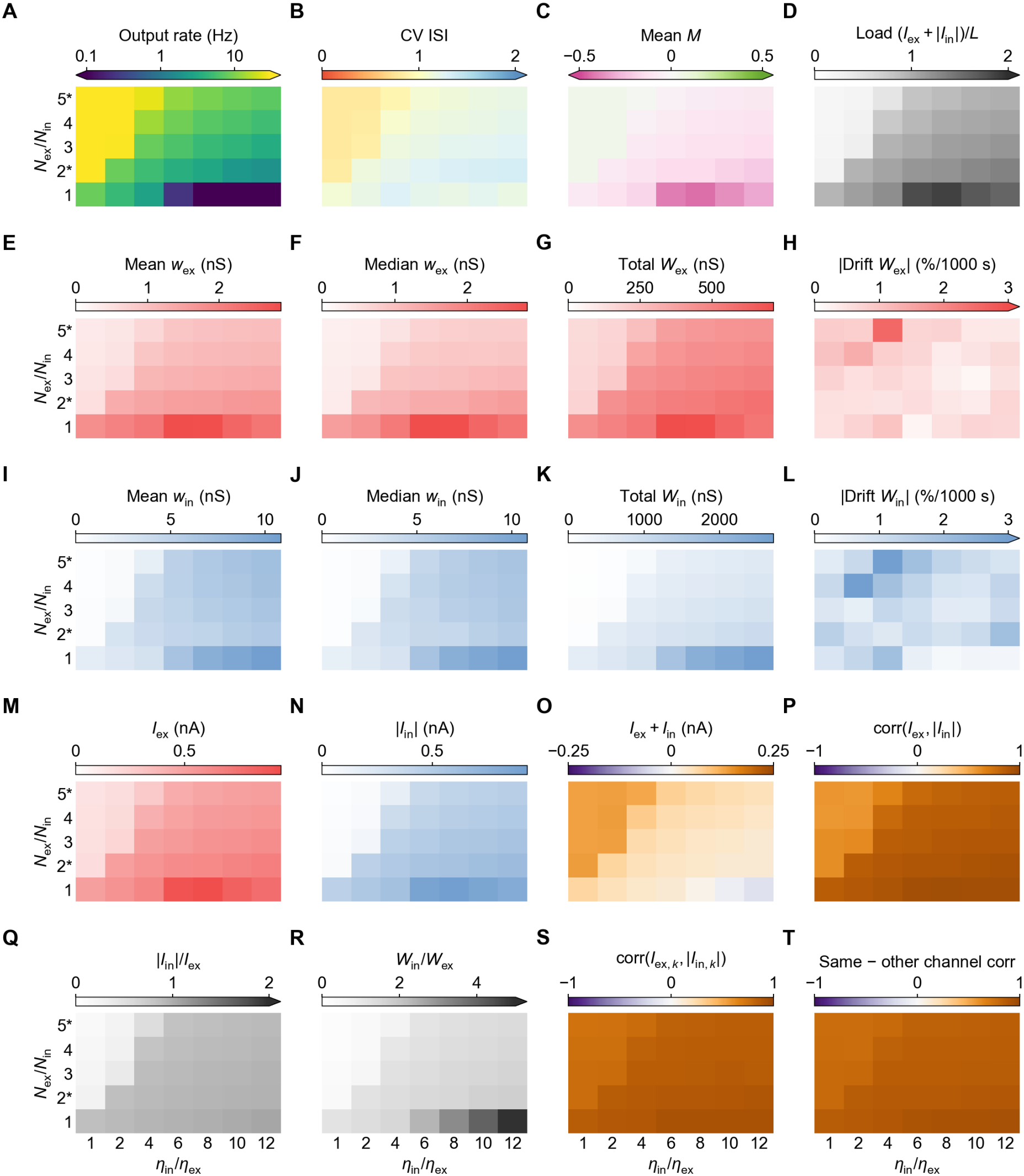
Input-ratio and learning-rate sweep with OU-driven inputs. One postsynaptic neuron receives five input channels of 100 inputs; the E and I inputs of each channel share one OU-modulated Poisson rate (mean 4 Hz). Rows: *N*_ex_*/N*_in_; columns: *η*_in_*/η*_ex_. 5* and 2*: 83/17 and 67/33 inputs per channel (*N*_ex_*/N*_in_ = 4.88 and 2.03). Means over five seeds after 50 000 s, from zero initial weights; rate, currents and *M* over the last 100 s, correlations over the last 1000 s (0.5-s bins). (A–D) Output rate, CV of the interspike interval, mean *M* and load (*I*_ex_ + |*I*_in_|)*/L*. (E–H) Mean, median and total excitatory weight, and absolute drift of the total over the last 5000 s. (I–L) Same for inhibition. (M–P) Excitatory and inhibitory current, their sum, and the correlation of the total currents. (Q–T) |*I*_in_|*/I*_ex_, *W*_in_*/W*_ex_, correlation of the E and I currents of the same channel, and its excess over pairs of different input channels. Colour scales as in Supp. Fig. 4.

**Supp. Fig. 4.**
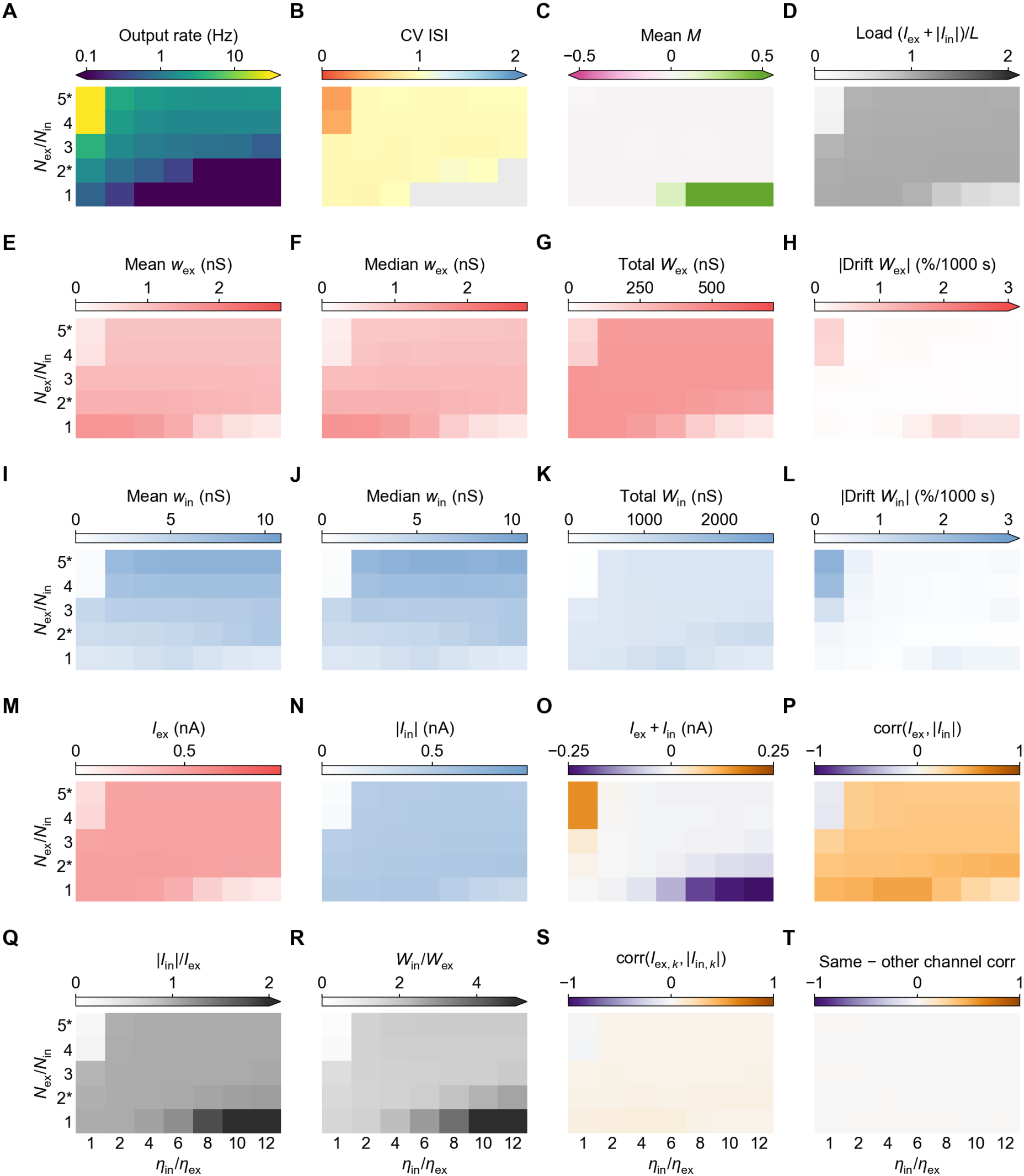
Input-ratio and learning-rate sweep with independent Poisson inputs. As Supp. Fig. 3, but every input fires an independent Poisson train at 4 Hz. Grey cells in B: too few spikes for a CV.

**Supp. Fig. 5.**
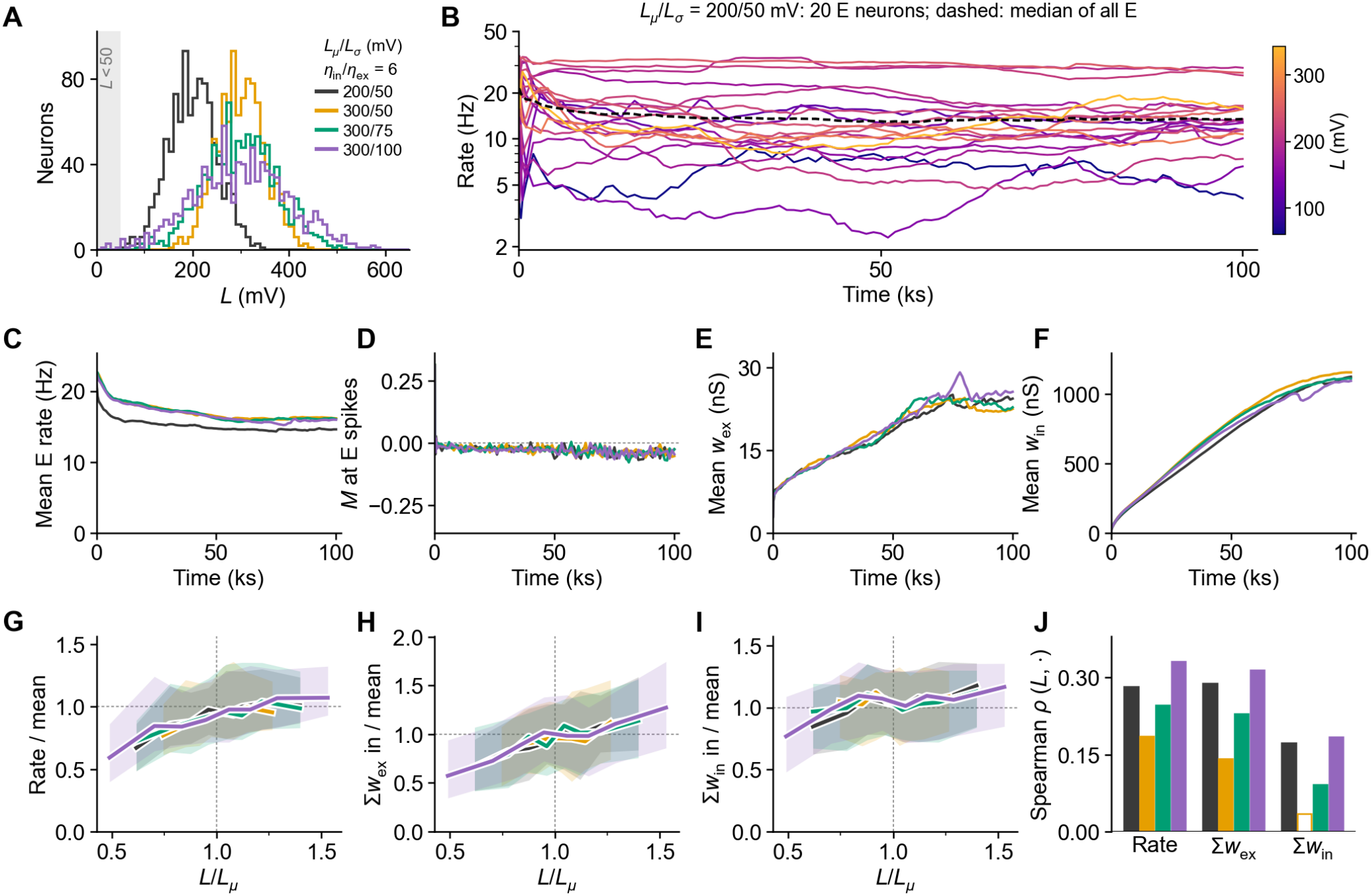
Metabolically regulated plasticity keeps firing rates stable across distributions of *L*. Four networks of 1000 neurons (800 E, 200 I; 2% connectivity; *η*_in_*/η*_ex_ = 6) with *L*_*µ*_*/L*_*σ*_ = 200*/*50, 300*/*50, 300*/*75 and 300*/*100 mV, run for 100 000 s. All four use the same seed, and hence exactly the same connectivity and the same draw *z*_*i*_ for every neuron, *L*_*i*_ = *L*_*µ*_ + *L*_*σ*_ *z*_*i*_: they differ only in the scale of *L*, and each neuron keeps its rank in *L*. One run per condition. **(A)** *L* of all neurons (shaded: *L <* 50 mV). **(B)** Firing rates of 20 E neurons at evenly spaced quantiles of *L* (colour; *L*_*µ*_*/L*_*σ*_ = 200*/*50 mV) stay within a stable range up to 100 000 s; dashed: median of all E neurons. Rates are spike counts over each 1000-s interval between checkpoints. **(C–F)** Mean E rate, mean *M* at E spikes (last 10 s before each checkpoint), and mean weight of E*→*E and I*→*E synapses. The mean rate settles over the first half of the run and *M* stays close to zero, while the weights keep changing: the mean E weight levels off after about 70 000 s, and the growth of the I weight slows (0.6–1.0% per 1000 s over 60–80 000 s, 0.3–0.7% over 80–100 000 s). **(G–I)** Final rate (last 1000 s), and summed incoming E and I weight, of each E neuron, divided by the mean over the E neurons of its network, against *L/L*_*µ*_. Lines: medians; bands: quartiles, in eight quantile bins of *L*. The four networks fall on similar curves: what matters is a neuron’s *L* relative to the network mean. **(J)** Spearman correlation of *L* with the measures in G–I (*n* = 800; normalisation does not change it); hollow bar: *p ≥* 0.05. The correlations are weak (*ρ ≤* 0.33) and grow with the relative spread of *L, L*_*σ*_ */L*_*µ*_.

**Supp. Fig. 6.**
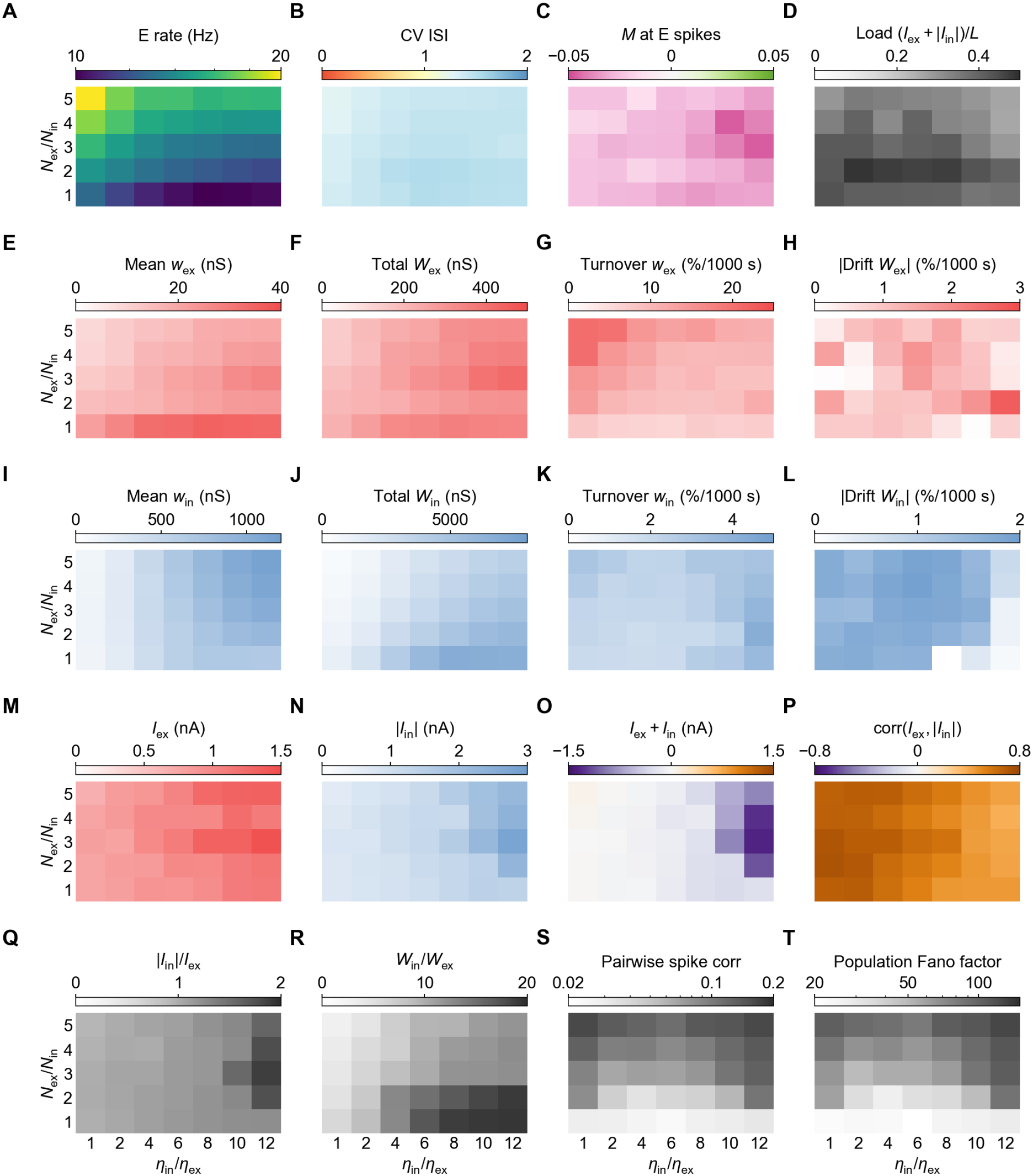
Ratio of excitatory to inhibitory neurons and learning-rate sweep in the recurrent network. Recurrent networks of 1,000 neurons, connected with 2% probability and initialized with zero weights. Rows: *N*_ex_*/N*_in_ (5, 4, 3, 2 and 1 correspond to 833/167, 800/200, 750/250, 667/333 and 500/500 neurons); columns: *η*_in_*/η*_ex_. One seed per cell; runs lasted 50 000 s. Values are means over the last ten checkpoints (40 000–50 000 s). The rate is computed over each 1000-s interval; the other activity measures and currents are averaged over the last 10 s of each interval. (A–D) Firing rate of E neurons, median CV of the interspike interval, mean *M* at E spikes and load (*I*_ex_ + |*I*_in_|)*/L*. (E–H) Mean and total excitatory weight onto E neurons, turnover (mean absolute change of single weights per 1000 s, in % of the mean weight) and absolute drift of the total over the last 10 000 s. (I–L) Same for inhibition. (M–P) Excitatory and inhibitory current onto E neurons, their sum, and the correlation of *I*_ex_ and |*I*_in_| over time (1-ms resolution). Currents are medians over 20 E neurons spanning the range of *K*. (Q–T) |*I*_in_|*/I*_ex_, *W*_in_*/W*_ex_, mean pairwise spike-count correlation and population Fano factor (20-ms bins). Each colour scale spans the values in this figure, except CV (0–2).

**Supp. Fig. 7.**
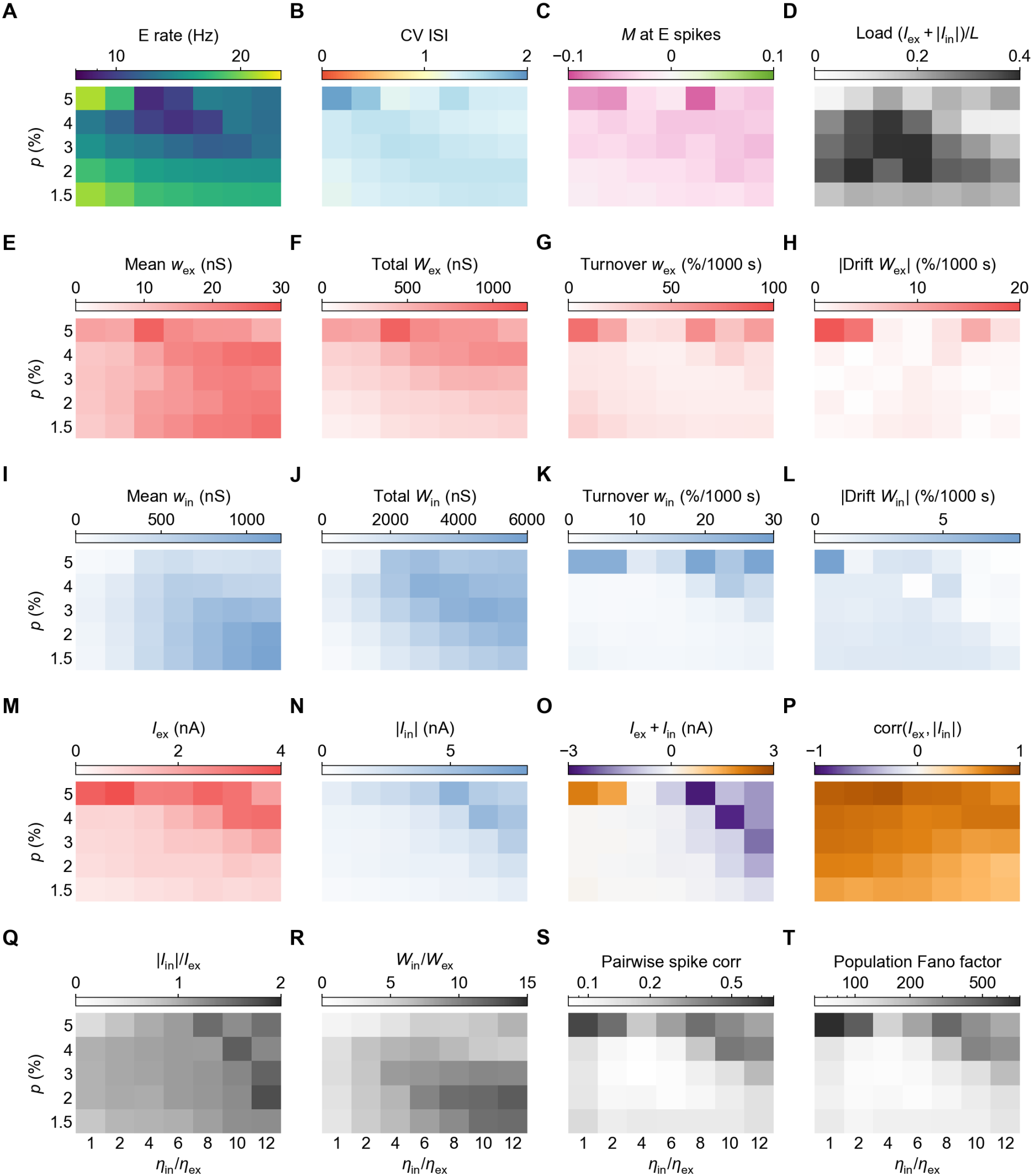
Connection probability and learning-rate sweep in the recurrent network. As Supp. Fig. 6, with *N*_ex_*/N*_in_ = 4 (800 E, 200 I neurons) and connection probability *p* = 1.5–5% (rows). The *p* = 2% row is the *N*_ex_*/N*_in_ = 4 row of Supp. Fig. 6. Colour scales span the values in this figure, so they differ from Supp. Fig. 6.

**Supp. Fig. 8.**
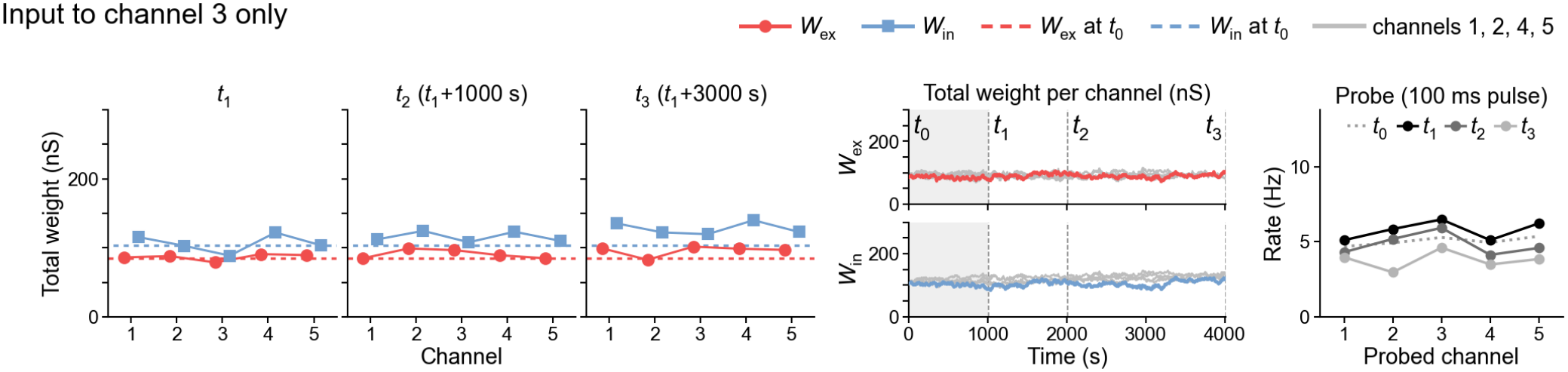
Stimulating a single channel does not create a lasting preference. As Fig. 4D (input alone; same seed and input spikes), but with the pulses to channels 1, 2, 4 and 5 omitted: only channel 3 is stepped from 4 to 10 Hz (10 pulses of 5 s, same times), while the other channels stay at 4 Hz. Left, total excitatory (red) and inhibitory (blue) weight per channel at *t*_1_–*t*_3_ (dashed, *t*_0_). Middle, total weight over time (channel 3 in colour; grey shading, training). Right, output rate evoked by a 100-ms pulse to each channel, with weights frozen at *t*_0_–*t*_3_.

**Supp. Fig. 9.**
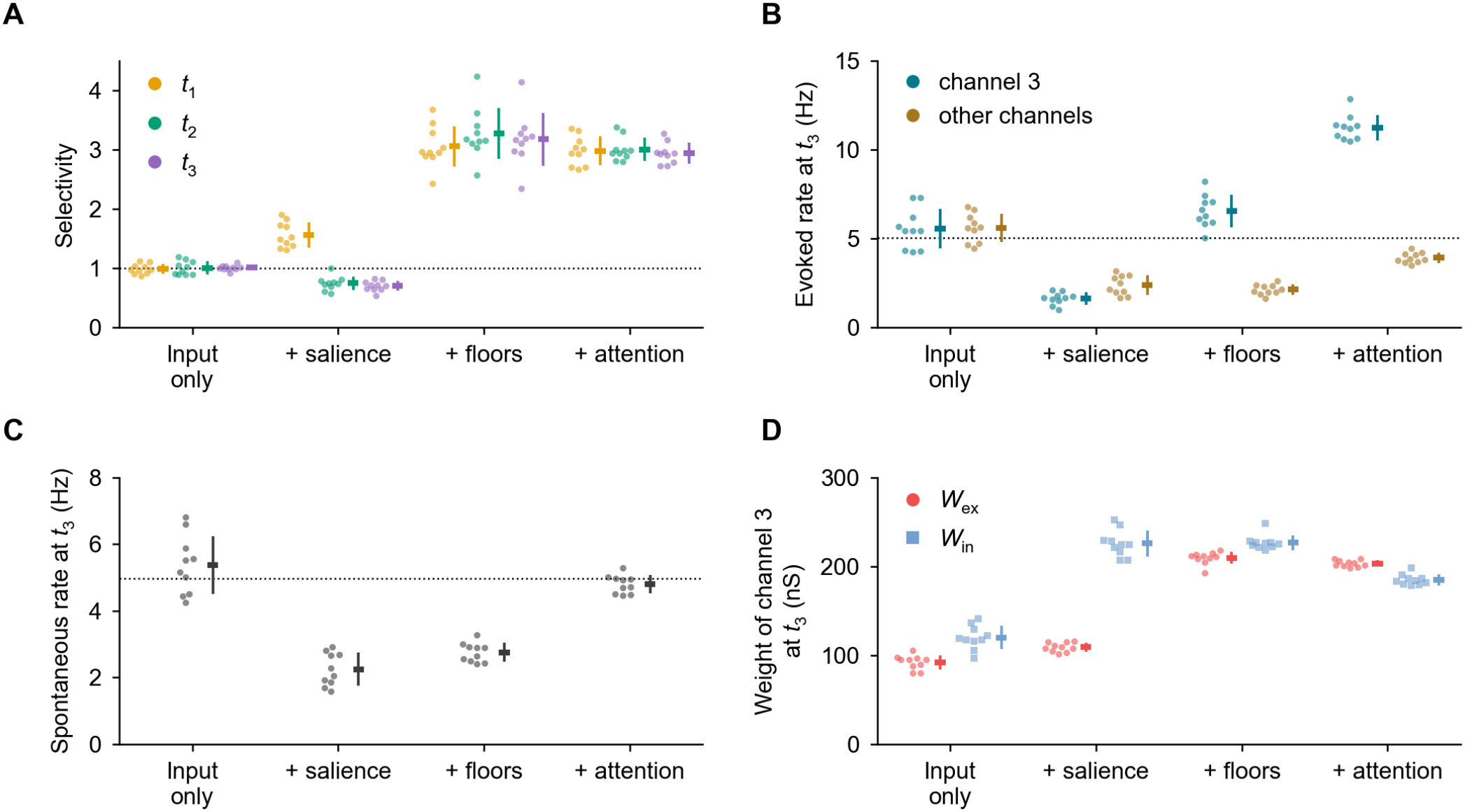
Receptive-field retuning across ten seeds. Conditions as in Fig. 4D–G. **A)** Selectivity for channel 3 at *t*_1_–*t*_3_. **B)** Output rate evoked at *t*_3_ by pulses to channel 3 (black) and to the other channels (grey, mean). **C)** Spontaneous output rate at *t*_3_. **D)** Total excitatory (red) and inhibitory (blue) weight of channel 3 at *t*_3_. Dots, seeds; bars, mean *±* SD; dotted lines, level at *t*_0_.

**Supp. Fig. 10.**
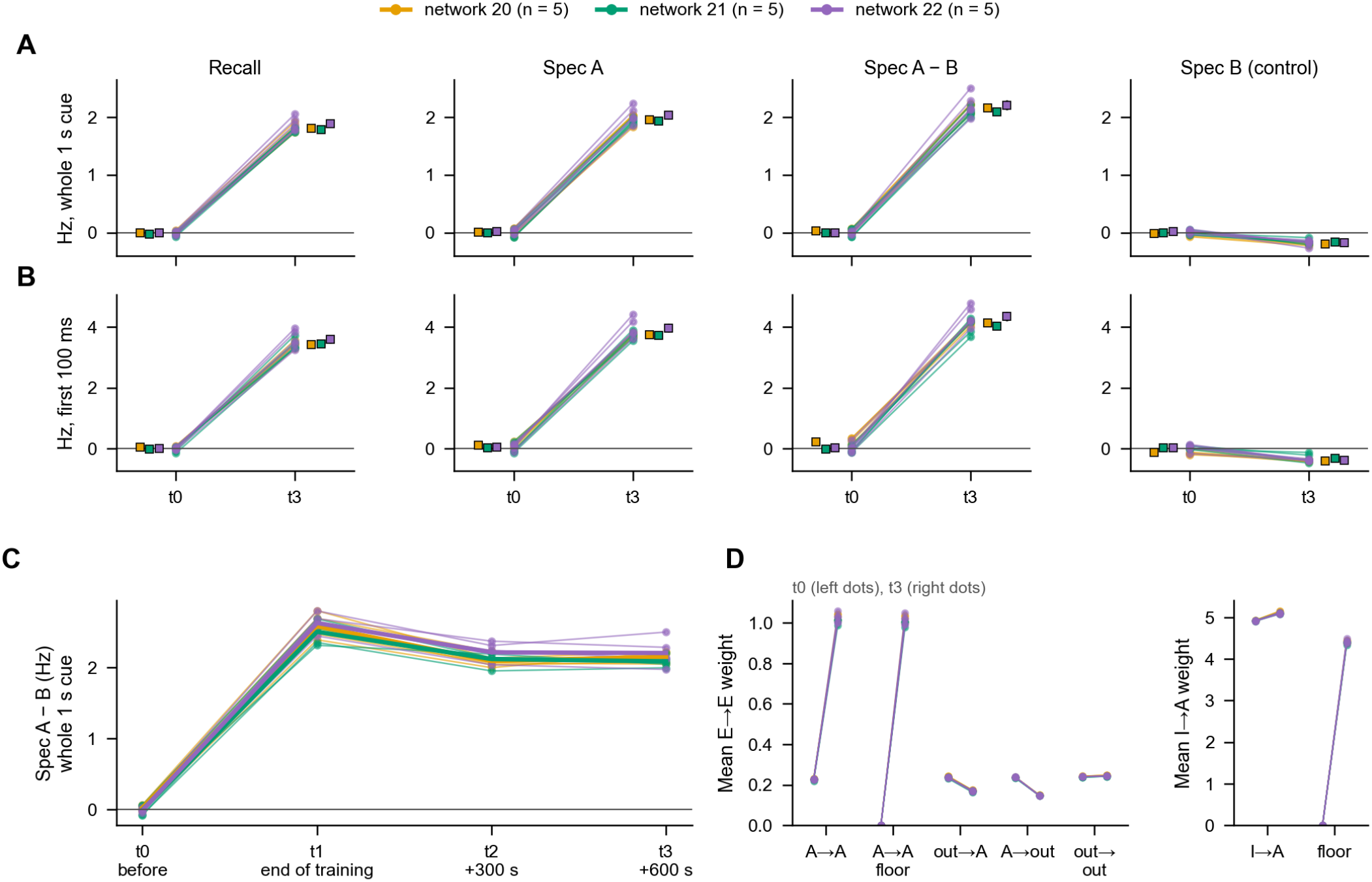
Assembly learning is reproducible across networks and choices of assembly. Fifteen networks (three seeds, colours; five assembly draws each) trained and probed as in Fig. 4. **A)** Recall, specificity of A, its difference from that of B, and specificity of B, over the whole cue, before training (*t*_0_) and 600 s after it (*t*_3_). Lines, single networks; squares, mean *±* s.e.m. per seed. **B)** As A, in the first 100 ms of the cue. **C)** Specificity of A relative to B (whole cue) from before training to 600 s after it; thick lines, seed means. **D)** Mean weights within and onto A, and between non-assembly neurons (out), at *t*_0_ (left dots) and *t*_3_ (right dots). A*→*A and I*→*A strengthen and consolidate (floors rise from zero), while out*→*A weakens.

**Supp. Fig. 11.**
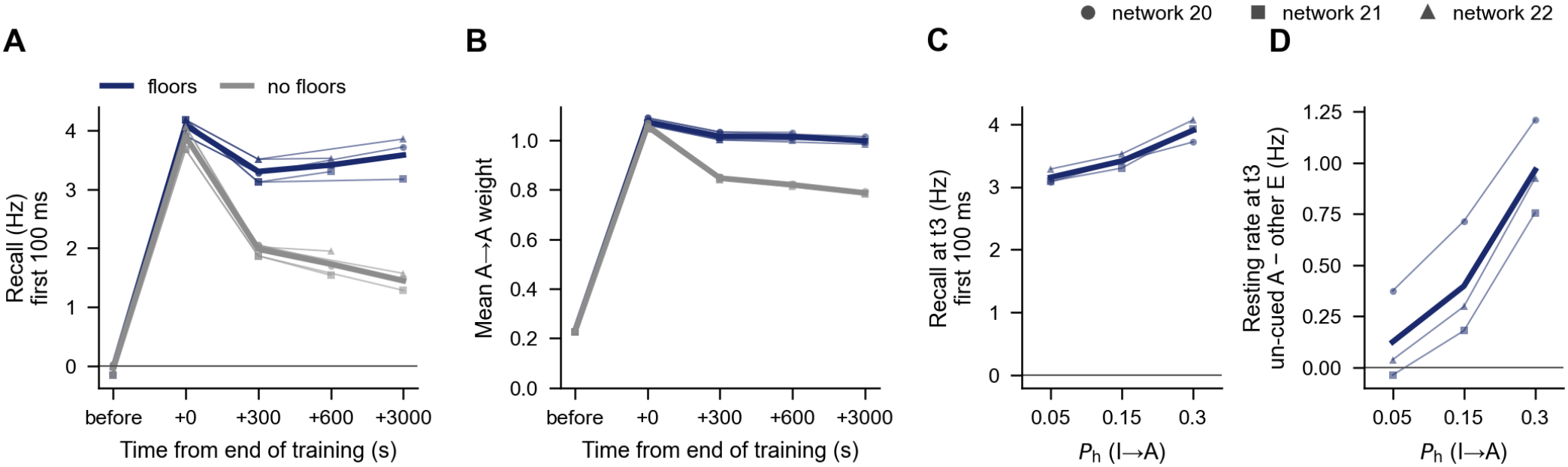
Floors preserve recall, and inhibitory floors set the resting rate of the assembly. One assembly pair in each of three networks (symbols); thick lines, means. **A)** Recall (whole 1 s cue) with floors (navy) and without (grey), from before training to 3,000 s after it. Time points are equally spaced for display; +600 and +3,000 s come from separate runs that are identical up to +300 s. **B)** Mean A*→*A weight in the same runs. **C)** Recall 600 s after training for different half-activation tags of the inhibitory floor, *P*_h,in_ (Fig. 5: 0.15). **D)** Resting rate of un-cued A neurons minus that of other excitatory neurons, same runs.

